# Phosphoproteomics identifies ERK/RSK substrates and reveals the groundworks for neural differentiation in human neuromesodermal progenitors

**DOI:** 10.64898/2026.12.08.772383

**Authors:** Elisenda Raga-Gil, Constance Alabert, Lindsay Davidson, Frederic Lamoliatte, Marek Gierlinski, Greg M. Findlay, Kate G. Storey

## Abstract

Regulation of cell differentiation is central to embryonic development and adult tissue homeostasis. Fibroblast Growth Factor (FGF)-ERK1/2(ERK)-signalling expands progenitor cell populations while its attenuation promotes their differentiation. In vertebrate embryos, retinoic acid inhibits FGF-ERK-signalling in epiblast cells known as neuromesodermal progenitors, promoting their neural differentiation. How ERK activity loss initiates differentiation is poorly understood. Here we use phosphoproteomics to map phosphorylation dynamics following acute inhibition of ERK in human embryonic stem cell-derived neuromesodermal progenitors. Motif analysis identified known and potential ERK and downstream RSK substrates that include ubiquitously expressed proteins and are enriched for functions in cytoskeleton, cell metabolism, cell cycle and chromatin/transcription, including multiple H3K9 methylation regulators. Using in vitro kinase assays and mass spectrometry we validate this approach, demonstrating that the histone-lysine-demethylase PHF2/KDM7C is an ERK and RSK substrate, while functional studies indicate a mechanistic link between ERK-signalling decline and chromatin-mediated control of cell fate. This dataset constitutes a unique resource which shows how ERK-signalling decline configures the molecular groundworks for differentiation.

## Introduction

Signalling via the ERK1/2 (ERK) Mitogen-Activated Protein kinase pathway regulates multiple related cell behaviours, including proliferation, growth, survival and differentiation^1^. This is achieved by phosphorylation of proteins that mediate key cellular processes: cell-cycle progression, metabolism and related cell size, shape and motility. Changes in ERK signalling strength and dynamics influence both cell fate decisions and differentiation as well as disease states. The biological outcome of ERK signalling depends on both cellular context and the integration of these downstream processes^2^. This is exemplified by Fibroblast Growth Factor (FGF) driven ERK activity during emergence of the vertebrate body plan^3,4^ when extension of limb buds, expansion of brain regions and elongation of the body axis are mediated by proliferative cell populations dependent on FGF signalling^5,6^. Importantly, differentiation then commences in such cell populations as FGF-ERK signalling declines^7,8,9-15^. Consistent with this, elevated RAS-ERK activity is a hallmark of many cancers, which are addressed by treatment with small molecule inhibitors of this pathway^16-18^.

Understanding the regulation of ERK signalling during normal development has provided insight into the molecular mechanisms underlying differentiation onset, including those studied during the generation of the vertebrate embryonic body axis. Here, FGFs and ERK signalling are localised in the primitive streak and adjacent epiblast, known as the Caudal Lateral Epiblast (CLE)^19^, later incorporated into the tailbud. Some of these epiblast cells are competent to contribute to neural and mesodermal lineages, and so such cells are known as NeuroMesodermal Progenitors (NMPs)^19-22^ with their neural differentiation initiated by decline in FGF-ERK signalling^7-9,12,23,24^ (Figure 1A).

**Figure 1.**
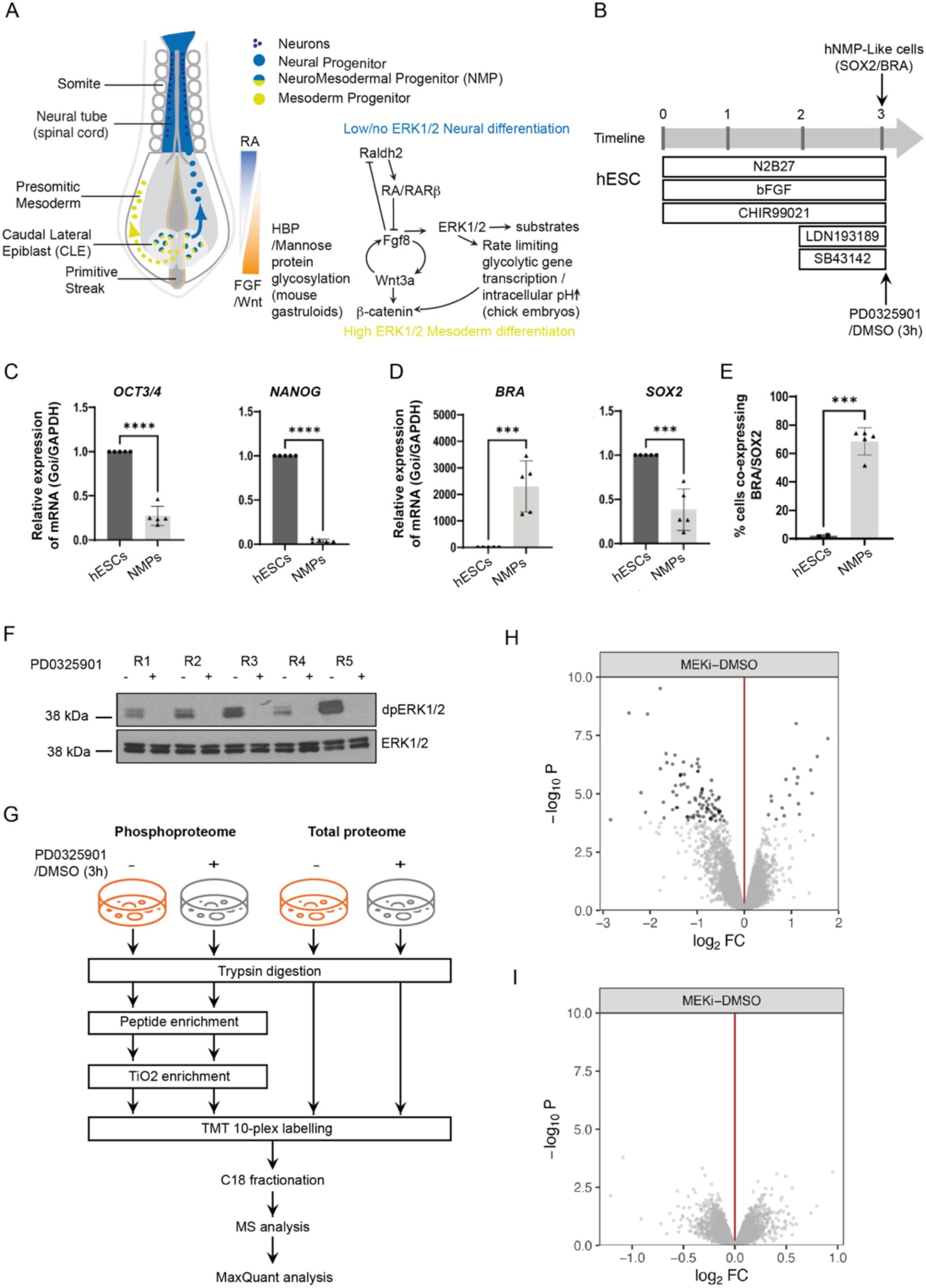
Context of endogenous NMPs, sample generation and validation. (A) E8.5 caudal mouse embryo schematic indicating the position of endogenous NMPs and key regulatory influences; (B) hESC differentiation protocol and timeline, MEKi was introduced for 3h at the end of D3 when NMPs have been generated; qPCR analysis of (C) pluripotency markers *OCT3/4* and *NANOG* and (D) NMP indicators *BRA* and *SOX2* in 5 biological replicates; (E) Flow cytometry data showing co-expression of SOX2 and BRA proteins in the majority of cells in NMP samples, compared to hESCs; (F) Western blot, comparing the NMP replicates (R) treated with MEKi (PD0325901) or DMSO vehicle control, confirming the dephosphorylation of the MEK1/2 target ERK; (G) Phosphoproteomic analysis steps, from sample collection to data analysis; (H) volcano plot of phosphoproteomic data highlighting significantly altered phosphopeptides dephosphorylation left, gain right (FDR < 0.05, dark grey); (I) volcano plot of total proteome comparison between MEKi and DMSO-treated samples showing no significant protein abundance changes. Error bars = SD, p-values *p<0.05, **p<0.01, *** p<0.001, and ****p<0.0001.

Importantly, body axis elongation depends on the maintenance of NMPs and continued mesoderm production, achieved by an intricate combination of FGF-ERK and Wnt signalling, as well as regulated glucose metabolism. FGF-ERK signalling acts in a positive regulatory loop with Wnt signalling in the caudal embryo, e.g.^25-27,28,29^, including cross phosphorylation of pathway components, e.g.^30,31^ reviewed in^19,20^. FGF-ERK signalling further supports Wnt signalling by promoting transcription of rate-limiting glycolysis-mediating enzymes^32^: linking cell signalling to regulation of glycolytic cell metabolism, which resembles Warburg metabolism/aerobic glycolysis characteristic highly proliferative cancer cells^33^. In NMPs, glycolysis facilitates acetylation and so stabilisation of the Wnt mediator β-catenin, thereby promoting mesodermal over neural fate in NMPs^34-36^. Recent advances using mouse embryonic stem cell (ESC) derived models further indicate requirement for a distinct glucose metabolism for early mesoderm specification via the hexosamine biosynthetic pathway (HBP), involving protein glycosylation upstream of both Wnt^37^ and ERK signalling^38^ (Figure 1A). In the elongating embryo, caudal FGF and Wnt ligands are both subject to inhibition by retinoic acid, synthesised in the differentiating paraxial mesoderm (Figure 1A)^9,39,40^. This coordinated loss of FGF-ERK/Wnt signalling is associated with transition from glycolytic to oxidative phosphorylation-mediated metabolism that underlies NMP neural differentiation onset^36,41^.

Notably, NMP-derived neural and mesodermal progenitors exhibit distinct cell behaviours; while neural progenitors remain epithelial, mesodermal progenitors undergo an epithelial-to-mesenchymal transition (EMT). This involves loss of epithelial cell-cell adhesion, leading to cell delamination and cell motility as mesenchymal cells are formed during gastrulation. These steps are mediated by FGF regulation of cell adhesion gene transcription^42,43^ basement membrane breakdown (via the HBP/ERK signalling)^38^ and direct phosphorylation-mediated regulation of actin cytoskeleton regulatory proteins^44^. In contrast, attenuation of FGF signalling promotes convergent extension-mediated movement of cells out of the CLE to form neural progenitors^10^ and cell cycle lengthening^45^, while elevated FGF-Ras signalling drives cell cycle and inhibits interkinetic nuclear migration (IKNM) characteristic of pseudostratified epithelia^46,47^. Along with these cell behaviour changes, FGF inhibition promotes neural progenitor gene expression, first shown for *Pax6* onset in chick embryos^7,8,9^. This was recapitulated in mouse embryos, where FGF or ERK inhibition increased chromatin accessibility across neural differentiation gene loci, in a step separable from subsequent neural gene transcription^24,48^. Importantly, this acceleration of neural differentiation following ERK inhibition is conserved in human ESC-derived NMPs^49,48^. Here, this step was captured genome-wide and implicated the loss of ERK signalling in the removal of the polycomb repressive complex (PRC) histone mark H3K27me3 and other chromatin regulatory complexes from neural differentiation genes^48^. Moreover, while differentiation genes were induced, others were downregulated, suggesting that differentiation involves prior or concomitant repression of genes that promote the less differentiated NMP cell state. Neural differentiation of NMPs is thus initiated by attenuation of FGF-ERK signalling, however, the specific substrates regulated by this decline have yet to be determined.

Here we take an unbiased phosphoproteomic approach to identify ERK substrates following acute exposure of hESC-derived NMPs to an inhibitor of the upstream ERK kinase, MEK1/2. This screen largely detected dephosphorylated peptides mapping to proteins containing phosphorylation motifs for ERK and/or its downstream effector RSK, uncovering known and potential new substrates of these kinases. Notably, this encompassed proteins that regulate cell behaviour, cell cycle progression, cell metabolism and chromatin accessibility, the latter including multiple mediators of histone H3K9 methylation. Among these we demonstrate that the histone lysine demethylase PHF2 (Plant Homeodomain Finger Protein 2/ KDM7C) is an ERK2 and RSK1 substrate and is required for onset of neural progenitor gene expression, consistent with its established role in H3K9 demethylation^50^. On a building construction site, “groundworks” are the preparatory tasks that involve clearance of existing structures and establishment of new foundations: this study shows that loss of ERK signalling institutes the groundworks for differentiation, rapidly dephosphorylating proteins that direct core cellular processes. This dataset constitutes a unique resource for identifying how ERK activity loss reconfigures the phosphoproteome for differentiation.

## Results

### Phosphoproteomics identifies ERK downstream targets in human NeuroMesodermal Progenitors

To identify proteins phosphorylated in response to FGF-ERK signalling in NMPs, a phosphoproteomic analysis was performed. These cells were first generated at scale using an established human NMP differentiation protocol^49^. Briefly, hESCs (H9 WiCell line) were cultured in N2-B27 medium supplemented with bFGF and the Wnt pathway agonist CHIR99021 for three days. On the third day, dual SMAD inhibition was introduced using LDN193189 (a selective inhibitor of BMP receptors ALK2/3/6)^51^ and SB431542 (TGF-βRI inhibitor targeting ALK4/5/7)^52^ (Figure 1B). To identify potential direct targets of ERK phosphorylation, at the end of day 3, cells were exposed briefly (3 hours (h)) to either the potent and selective MEK1/2 inhibitor PD0325901^52^ (hereafter MEKi) (3μM) or DMSO vehicle control and then harvested for protein extraction (Figure 1B). Five biological replicate pairs (MEKi-treated and DMSO-treated) were generated from five separate hESC differentiations. Successful generation of NMP cells was validated by qPCR and flow cytometry. As expected, differentiation led to downregulation of pluripotency-associated genes *OCT4* (*POU5F1*) and *NANOG*, along with the induction of the mesodermal progenitor marker *BRACHYURY* (*BRA*) and reduced levels of *SOX2*, which is transcriptionally downregulated as pluripotent cells become NMPs^53^ (Figures 1C–D, Supplementary data 1). Flow cytometry further confirmed the co-expression of BRA and SOX2 proteins, characteristic of NMP identity^53,54^ (Figure 1E). Finally, Western blotting was used to determine that 3h MEKi exposure robustly reduced phosphorylated ERK (dpERK) levels in all five replicates, confirming effective pathway inhibition (Figure 1F).

Following validation of NMP identity and effective MEK1/2 inhibition, all ten samples were processed for phosphoproteomic analysis. Samples were digested and subjected to phosphopeptide enrichment using titanium dioxide (TiO₂) affinity chromatography, followed by tandem mass tag (TMT) multiplex labelling^55-57^. Mass spectrometry was then performed to quantify both the phosphoproteome and total proteome (Figure 1G).

An initial principal component analysis (PCA) of the phosphoproteomic data (Figure S1) showed limited separation between treatment groups, as expected for closely related cell states with only 3h MEKi exposure. To detect small but reproducible changes, we therefore applied differential expression analysis using the limma package in R ^58^. This empirical Bayes-based method reduces variances toward a global trend, enhancing power for datasets with subtle change^59,60^.

This analysis identified 241 significantly altered phosphopeptides (adjusted p-value (Benjamini–Hochberg FDR) < 0.05; Figure 1H) (see interactive Shiny app). Of these, 183 showed reduced phosphorylation, while 58 exhibited increased phosphorylation after 3h MEK1/2 inhibition. These peptides mapped to 102 unique phospho-sites across 80 proteins (Supplementary data 2). Importantly, phosphorylation changes were not due to change in protein abundance, as the corresponding total proteome showed no significant differences (Figure 1I). A heatmap of the significantly regulated phosphopeptides visually confirmed predominant dephosphorylation following MEK1/2 inhibition, alongside a small subset of proteins that retained or gained phosphorylation (Figure 2A).

**Figure 2.**
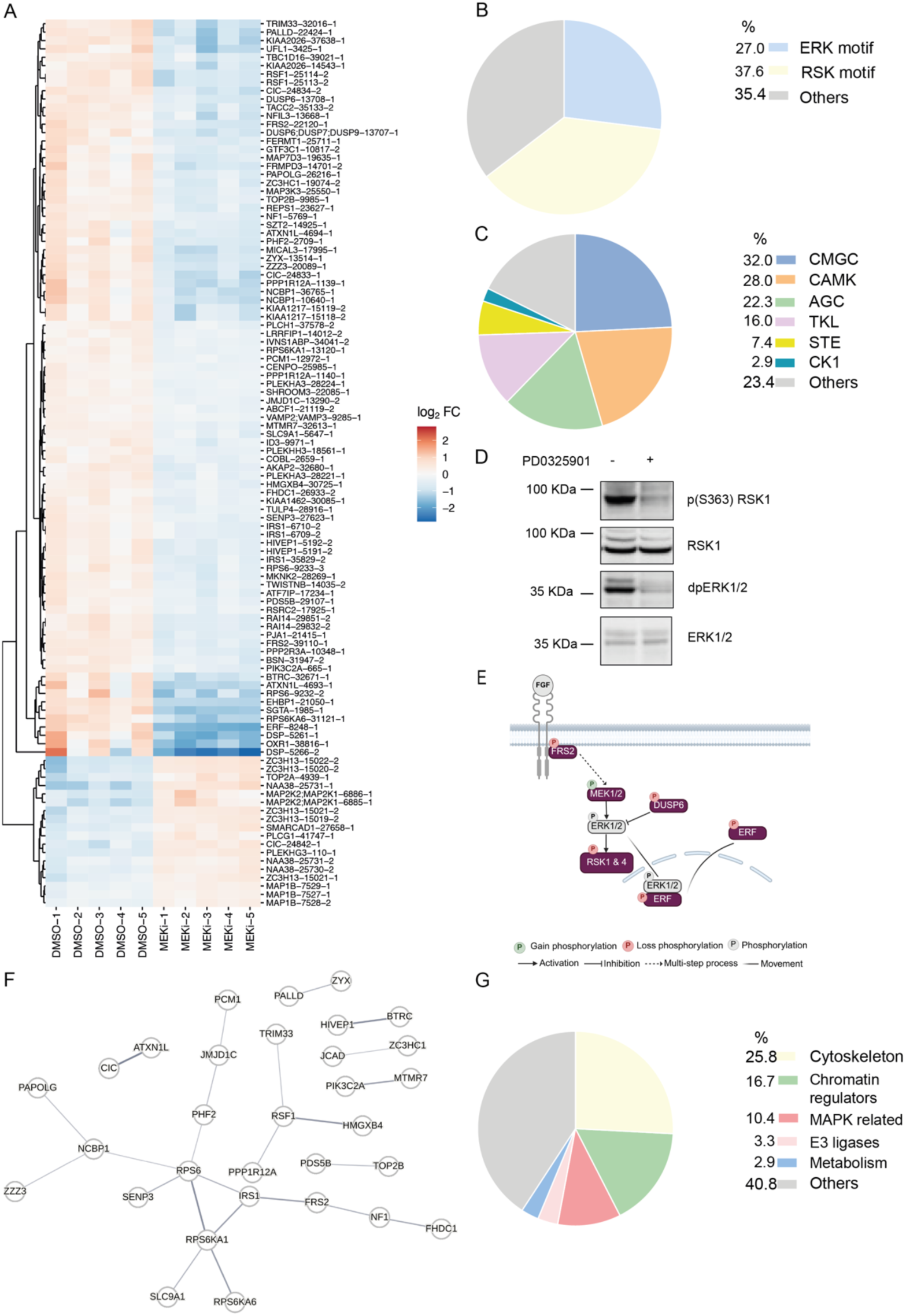
Phosphoproteomic analysis of acute MEKi exposure in neuromesodermal progenitors. (A) Heatmap of significantly regulated phosphopeptides showing log₂ fold changes, dephosphorylation blue, gain/maintenance orange. Proportion of (B) peptides matching ERK (S/T-P, P-X-S/T) or RSK (R-X-X-S/T, R-X-S/T) motifs, and those with Other motifs; (C) kinase prediction for peptides in the “Others” category in B; (D) Western blot validation of dephosphorylation at Ser363-RSK1 (antibody recognises same phospho-site in further RSK1 isoform at S347 reported in the Shiny App) and ERK 42/44 (Thr202/Tyr204) in hNMP + PD0325901 for 3h (representative of 4 biological replicates, Figure S3); (E) Summary of phosphorylation changes detected in MAPK/ERK pathway proteins (Image created with BioRender.com); (F) STRING analyses capturing reported relationships between dephosphorylated proteins: links indicative of regulation by the same up-stream pathway or cell metabolic status and not necessarily a direct association or regulatory relationship (line thickness represents protein-protein association confidence score); (G) significantly changed proteins by functional classification.

### Kinase motif analysis and prediction identified known and potential novel ERK/RSK substrates for downstream validation

A subset of detected proteins (16/80, 20%) was previously validated direct ERK or RSK substrates (Supplementary data 3). To identify further potential direct targets of ERK or its immediate downstream effectors, we next analysed sequence motifs surrounding significantly regulated phospho-sites. We focused on consensus motifs for ERK Ser /Thr-Pro (S/T-P) and the ERK1/2 effector kinase, RSK, Arg-X-X-Ser and Arg-X-Ser (R-X-X-S/T, R-X-S/T). Motif alignments were performed using curated data from Johnson et al^61^ accessible at kinase-library.phosphosite.org. This resource aligns amino acid sequences from -5 to +5 relative to the phospho-site and compares these against experimentally validated kinase motifs.

Manual assignment of significantly changed phosphopeptides revealed that the majority contained canonical motifs for ERK and RSK (Figure 2B), consistent with MEKi-mediated suppression of the MEK1/2-ERK-RSK axis. This was further supported by phosphorylation motif logo analysis, which illustrates amino acid enrichment and positional preferences within identified sequences (Figure S2). However, although characteristic of ERK (S/T-P) and RSK (R-X-X-S/T), these motifs are not exclusive to these kinases^62,63^. To investigate further potential kinase-substrate relationships, we undertook kinase prediction analysis using the Kinase Library tool^61^. This revealed strong enrichment for the CMGC kinase family (including ERK), consistent with ERK-like motifs in 27% of identified proteins (Figure 2C; Supplementary Data 2). Moreover, while 37.6% of proteins displayed RSK-type motifs, only 17% of predicted kinases were classified within the AGC kinase family (including RSK) (Supplementary Data 2). In contrast, CAMKs accounted for 21% of predicted kinases, suggesting that the assigned RSK-type motifs in our analysis may be phosphorylated by kinases beyond the AGC family. Notably, the combined representation of AGC and CAMK kinases closely approximated with the proportion of manually assigned RSK-type motifs in the dataset, consistent with shared substrate recognition across these kinase families (Figure 2C; Supplementary Data 2).

Impact on the MAPK/ERK pathway was further validated using a variety of approaches. A phospho-specific antibody available for RSK1 Ser363 (identified in the screen) was used to confirm that this was dephosphorylated in NMPs after MEK1/2 inhibition (Figure 2D, Figure S3). Motif analyses were further consistent with broader changes in MAPK pathway components in our dataset, including dephosphorylation of FRS2, DUSP6, ERF and the ERK substrates RSK1 and RSK4 (Figure 2E, Table S1). In contrast, phosphorylation of MEK1/2 itself was increased, indicative of compensatory feedback activation (Figure 2E). STRING network analysis further revealed functional clusters across MAPK and PI3K signalling, with RSK1 (RPS6KA1), RSK4 (RPS6KA6), and IRS1 forming a cohesive interaction subnetwork (Figure 2F). Together, these analyses validated site-specific dephosphorylation on RSK1 in NMPs and documented phosphorylation changes consistent with MEK1/2 pathway inhibition in these cells.

### Functional classification of phosphoproteomic changes reveals major dephosphorylation of cytoskeletal, cell metabolism and chromatin regulators

To understand better the biological processes influenced by ERK signalling in NMPs and to guide candidate selection for further validation, we manually classified significantly changed phosphoproteins by function. This identified proteins acting in key categories: regulators of the cytoskeleton, cell metabolism and chromatin, and E3 ligases (Figure 2G).

Consistent with MEK-ERK signalling driving focal-adhesion turnover^64^ and actin remodelling^65^ the largest class of proteins identified was linked to cytoskeletal organisation (Figure 2D, Table 1). This included regulators of actin and microtubules (e.g. FHDC1^66,67^, PALLD^68,69^, MAP1B^70^) and proteins implicated in EMT, a process characteristic of mesoderm progenitors differentiating from NMPs^71,72^ (e.g. PALLD^73,74^, PLCγ1 (PLCG1)^75-77^). These findings align with the established ERK phosphorylation of the cytoskeletal components that mediate cell migration and motility^78,79^. Moreover, the dephosphorylation of myosin phosphatase-targeting subunit 1 (MYPT1) at the validated RSK site S507 inhibits protrusive and contractile forces mediating cell motility^80^ (Table 1), and so would abrogate EMT and favour epithelial cell organisation. Consistent with the latter was the dephosphorylation proteins that regulate neuroepithelial cell morphology and behaviour, including IKNM, e.g. SHROOM3^81,82^, TACC2^83^. Together, these findings support a role for signalling downstream of ERK in regulating cell architecture that underpins cell fate divergence of NMPs.

**Table 1.**
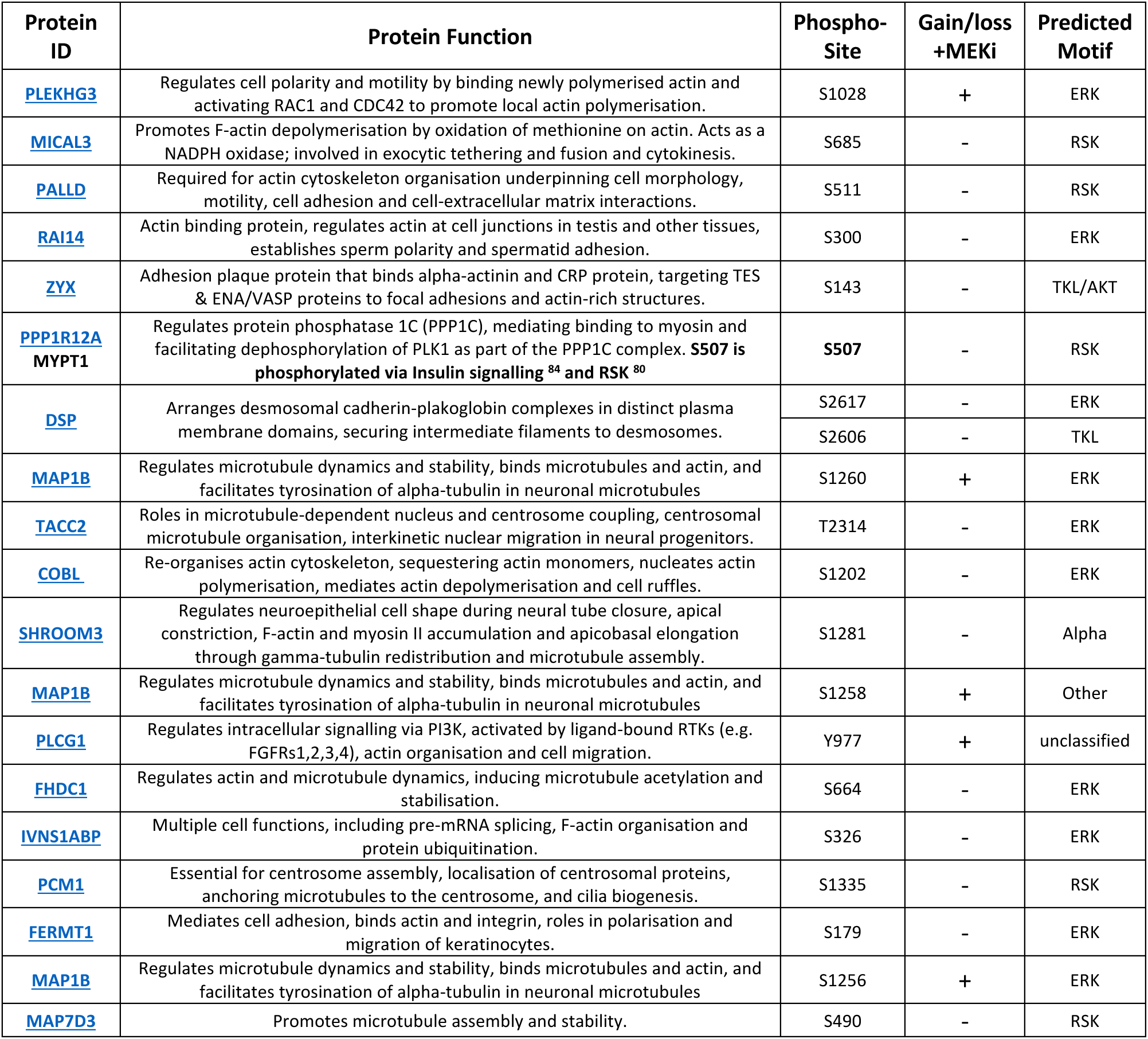
Cytoskeleton-associated proteins with significantly changed phosphorylation sites, arranged from lowest to highest FDR (FDR < 0.05). Hyperlinks to protein on Phosphosite.org (PhosphoSitePlus v6.8.2). References in bold are to functional studies that validate ERK2 or RSK1 phosphorylation of reported phosphorylation sites in other contexts. Motifs are classified as ERK, RSK, or ‘other’, where ‘other’ denotes phosphosites not matching canonical ERK (S/T-P) or RSK (R-X-X-S/T) motifs. Kinase predictions for these sites (Supplementary Data 2). Note texts in all tables may include information from UniProtKB and PhosphoSitePlus.

In addition to the regulation of cell shape and movement, F-actin participates in membrane trafficking processes, including many forms of exo and endocytosis^85,86^. Intriguingly, among the metabolism-related proteins identified (Table 2), EH domain protein (EHBP1) plays multiple roles in secretory protein recycling. Acting with EHD2, EHBP1 links the actin cytoskeleton to clathrin-mediated endocytosis of GLUT4 and together with EHD1 mediates insulin/PI3K-dependent recycling of this glucose transporter back to the plasma membrane^87^. An impact on GLUT4 trafficking is further supported by dephosphorylation of VAMP2/3, SNARE complex components that mediate vesicle membrane docking and fusion, with VAMP2 implicated in insulin-dependent incorporation of GLUT4 into the plasma membrane^88^. Moreover, PIK3C2A (a PI3K-pathway mediator of GLUT4 trafficking), underwent dephosphorylation at S259, a site whose phosphorylation is required for its proteasomal degradation^89^. This is consistent with activation of PI3K signalling in response to MEK1/2 inhibition^90,91^. Dephosphorylation of further PI3K pathway components, IRS1 (including one consistent with a RSK consensus motif), FRS2 and RPS6 (STRING network, Figure 2F) and SZT2 (KICSTOR complex component that scaffolds GATOR complexes to regulate mTORC1^92,93^, Table 2,) however, suggests a complex impact on PI3K signalling and the regulation of protein synthesis and glucose metabolism following ERK signalling decline.

**Table 2.** Cell metabolism-associated proteins with significantly changed phosphorylation sites, arranged from lowest to highest FDR (FDR < 0.05). Hyperlinks to protein on Phosphosite.org (PhosphoSitePlus v6.8.2). References in **bold** are functional studies that validate ERK2, RSK1 phosphorylation of reported site or another kinase reported to phosphorylate this site in a different context(s). Motifs are classified as ERK, RSK, or ‘Other’, where ‘Other’ denotes phosphosites not matching canonical ERK (S/T-P) or RSK (R-X-X-S/T) motifs. Kinase predictions for these sites (Supplementary Data 2).

| **Protein ID** | **Protein Function** | **Phospho-site** | **Gain/loss +MEKi** | **Predicted Motif** |
|---|---|---|---|---|
| **EHBP1** | Couples endocytic vesicles to the actin cytoskeleton and plays a central role in insulin-stimulated GLUT4 (hexose) transport/exocytosis | S987 | - | RSK |
| **IRS1** | Phosphorylated by the insulin receptor, binds specifically to SH2-domain-containing proteins (e.g. PI3K p85 subunit or GRB2). Activates PI3K when attached to the p85 subunit | T530 | - | Other |
| **SLC9A1**<br>**NHE-1** | Na+/H+ exchanger that regulates intracellular pH and cell volume. SLC9A1 phosphorylation by RSK1 increases proton export rate. Eliminates acids generated by active metabolism or to counter adverse environmental conditions **<sup>96,97</sup>** | **S703** | - | RSK |
| **PIK3C2A** | Generates PtdIns3P and PtdIns(3,4)P2, acting as second messengers. Required for translocation of the glucose transporter SLC2A4/GLUT4 to the plasma membrane and glucose uptake in response to insulin-mediated RHOQ activation **<sup>89</sup>** | **S259** | - | ERK |
| **SZT2** | KICSTOR complex component that negatively regulates TORC1, and recruits GATOR1 complex to lysosomal membranes. Allows interaction with GATOR2 and the RAG GTPases. Implicated in glucose regulation of mTORC1. | S2078 | - | ERK |
| **IRS1** | Phosphorylated by insulin receptor this protein binds specifically to SH2-domain-containing proteins (e.g. PI3K p85 subunit or GRB2), activating PI3K when attached to p85 subunit. This site phosphorylated by PKB and PKA<sup>101</sup> | S629 | - | RSK |
| **VAMP2** | Mediates transport vesicle fusion with target membranes. Essential for Ca<sup>2+</sup>-dependent insulin granule exocytosis in pancreatic β-cells and implicated in glucose-stimulated insulin secretion. Modulates the gating characteristics of the rectifier voltage-dependent potassium channel KCNB1 This site is phosphorylated in vitro by CaMKII **<sup>102</sup>** | S61 | - | Other |

These findings implicate insulin-mediated GLUT4 in NMP metabolism and appear consistent with the switch away from the FGF-driven glycolytic metabolism characteristic of NMPs^94;95^. Supporting this, we observed dephosphorylation of the ubiquitously expressed sodium-hydrogen antiporter SLC9A1/NHE-1 at the functionally validated RSK1 site S703, phosphorylation of which is required for proton export^96-98^ and reduction of which would result in a low pH unfavourable for glycolytic enzyme activity^35,99,100^. Together, these data suggest roles for the direct phospho-regulation of cell metabolism proteins by ERK signalling in the control of NMP specification.

A smaller subset of phospho-regulated proteins consisted of E3 ligases in ubiquitin and ubiquitin-like systems, including TRIM33, UFL1, ZC3HC1/NIPA, and BTRC (Figure 2D, Table S2). These ligases are implicated in protein turnover and transcription factor stability, particularly during the cell cycle. Their dephosphorylation following MEK1/2 inhibition suggests that ERK signalling contributes to the regulation of these processes in NMPs. Finally, chromatin regulators were the second largest group of phospho-regulated substrates (Figure 2D, Table 3). This comprised multiple transcriptional repressors, including the ubiquitously expressed protein Capicua (CIC) and its co-repressor ATXN1L. Significantly, CIC is a tumour suppressor, shown in mammalian cell lines to be inactivated by ERK phosphorylation at multiple sites^103^. Here, we identified three known CIC phosphorylation sites, including S1409, which impairs binding of the importin KPNA3 and promotes CIC cytoplasmic retention and/or degradation^104^; RSK-dependent phosphorylation sites, including residues S301 (and S173^103^) that mediate 14-3-3 binding/sequestering and nuclear export ^104,105^ and a yet uncharacterised site (S1373), indicative of the complex multi-site control of CIC function. Upon ERK signalling loss, CIC translocates to the nucleus, where it represses ERK-dependent transcription of oncogenes of the *PEA3* and *ETS* family^104^, as well as *YAP1* in the Hippo pathway ^106^. The most significantly dephosphorylated protein was a further transcriptional repressor, ERF (Ets2 Repressor Factor), nuclear export of which is promoted by ERK phosphorylation, relieving its repressive activity^107,108^. ERF regulates ETS-dependent transcriptional programmes in other contexts^109,110^ and is phosphorylated by ERK at multiple sites, including the S21 site identified here^111^, which is required for its cytoplasmic localisation^112^. These findings suggest that multiple ERK-responsive transcriptional repressors enter the nucleus as ERK signalling declines in NMPs, inhibiting oncogenic transcription factor expression, impacting cell proliferation and EMT^113^.

**Table 3.** Chromatin regulating proteins with significantly changed phosphorylation sites, arranged from lowest to highest FDR (FDR < 0.05). Hyperlinks to protein on Phosphosite.org (PhosphoSitePlus v6.8.2). References in bold are to functional studies that validate ERK or RSK phosphorylation of reported phosphorylation sites in other contexts (except ID3 S5 site reference, which documents CDK2). Motifs are classified as ERK, RSK, or ‘Other’, where ‘Other’ denotes phosphosites not matching canonical ERK (S/T-P) or RSK (R-X-X-S/T) motifs. Kinase predictions for these sites (Supplementary Data 2).

| **Protein ID** | **Protein Function** | **Phospho-site** | **Gain/loss +MEKi** | **Predicted Motif** |
|---|---|---|---|---|
| ERF | ERK-regulated ETS Repressor Factor controls ETS-dependent gene expression and extraembryonic development **<sup>112</sup>** | **S21** | - | ERK |
| **CIC** | HMG-box transcriptional repressor, interacts with ATXN1 and ATXN1L, tumour suppressor involved in neural development | S1373 | - | ERK |
| **ZZZ3** | Component of ATAC core module, a complex with histone acetyltransferase activity on histones H3 and H4. | S89 | - | RSK |
| **RSF1** | SWI/SNF complex subunit, PRC1 H2A Ub-target gene silencing | S392 | - | RSK |
| **CIC** | HMG-box transcriptional repressor that interacts with ATXN1 and ATXN1L, a tumour suppressor involved in neural development **<sup>104,105</sup>** | **S1409** | + | ERK |
|  |  | **S301** | - | RSK |
| **HMGXB4** | HMG-box repressor negatively regulates Wnt/beta-catenin signalling | S197 | - | ERK |
| **SMARCAD1** | SWI/SNF complex DNA helicase | S214 | + | Other |
| **JMJD1C** | Histone demethylase regulating histone mark H3K9me3 | S320 | - | Other |
| **PHF2/KDM7C** | Lysine/Histone demethylase regulates H3K9me3 and other proteins | S625 | - | ERK |
| **ATXN1L** | Chromatin-binding factor interacts with CIC and ATXN1 to repress MYC cell-cycle genes and Notch signalling | S615 | - | Other |
| **ATF7IP** | Couples transcription factors to the transcriptional apparatus; mediates nuclear localisation and activation of H3K9 methyltransferase SETDB1 | S558 | - | RSK |
| **LRRFIP1** | GC-rich DNA–binding transcriptional repressor regulating growth factor gene expression; also modulates innate immune signalling through TLR pathways. | S75 | - | RSK |
| **NFIL3** | Transcriptional repressor or activator acting at promoters with activating transcription factor (ATF) sites. | S353 | - | ERK |
| **ATXN1L** | Chromatin-binding factor interacts with CIC and ATXN1 to repress MYC cell-cycle genes and Notch signalling | S62 | - | Other |
| **ID3** | Regulates cell cycle progression and an inhibitor of differentiation<sup>116</sup> negatively regulates bHLH binding | S5 | - | ERK |

Similarly, dephosphorylation of an ERK site in the transcriptional repressor of Wnt/β-catenin, HMGXB4^114^, raised the possibility that FGF-ERK restrains this activity in NMPs, while its dephosphorylation permits Wnt/β-catenin repression and so promotes neural differentiation. A further potential regulatory mechanism is suggested by the dephosphorylation of ID3 S5, a helix-loop-helix (HLH) protein that regulates cell cycle progression and inhibits differentiation by binding/sequestering basic HLH proteins^115^.

A prominent finding was the dephosphorylation of multiple direct regulators of chromatin organisation (Table 3). RSK phosphorylation of RSF1 (Remodelling and Spacing Factor 1 and SNF2h/SMARCA5 ATPase form the RSF chromatin remodelling complex^117^) may link FGF-ERK signalling to nucleosome remodelling^118^ and PRC1-mediated H2A ubiquitination and gene silencing^119^. Interestingly, three further chromatin-modifying proteins identified (JMJD1C/KDM3C, ATF7IP, PHF2/KDM7C) all contribute to the regulation of the gene silencing histone mark H3K9Me3, suggesting that their dephosphorylation following a decline in ERK signalling may exert global effects that underpin engagement of the neural differentiation programme. While ATF7IP promotes the nuclear localisation and activity of the H3K9 methyltransferase SETDB1 ^120^, JMJD1C/KDM3C^121,122^ and PHF2/KDM7C^123-125^ act as H3K9 demethylases. To explore whether ERK signalling might direct H3K9 methylation through phosphorylation of its regulators, we chose to investigate PHF2 (as this exhibited dephosphorylation within a single predicted ERK motif, Table 3), determining whether it is indeed an ERK substrate and assessing its functional significance.

### PHF2/KDMC7 is an ERK2 and RSK1 substrate phosphorylated at multiple sites

To determine whether PHF2/KDM7C is a direct ERK kinase substrate we performed in vitro thiophosphorylation assays using the ATP analogue ATPγS, which enable detection of kinase activity in the absence of phospho-specific antibodies and without radiolabelling^126^. Three GST-tagged PHF2 fragments corresponding to the N-terminal (amino acids 1-365), central (366-734), and C-terminal (735-1096) regions were purified and incubated with recombinant active GST-ERK2 aa2-360 kinase. Thiophosphorylated residues on PHF2 were detected with a Thiophosphate ester-specific antibody. Samples included controls lacking substrate or kinase, GST alone and myelin basic protein (MBP) as a positive control for kinase activity. A distinct band was observed when the central fragment (containing S625 identified in our phosphoproteomic screen) was incubated with active ERK2, indicating ERK2-dependent phosphorylation within this region (Figures 3A, B). Further experiments detected no phosphorylation in the N-terminal region (Figure S4), but a clear band was observed for the C-terminal fragment (Figure S5). This thiophosphorylation assay thus established that ERK2 can phosphorylate PHF2 in vitro. To identify specific sites phosphorylated by ERK2, samples from in vitro kinase assays using regular ATP were next subjected to in-gel digestion, followed by mass spectrometry (Figure 3C). This confirmed phosphorylation at S625, identified in our phosphoproteomic screen, and revealed additional phosphorylation sites, including S655, a reported AMPK phosphorylation site^125^ (Figure 3C).

**Figure 3.**
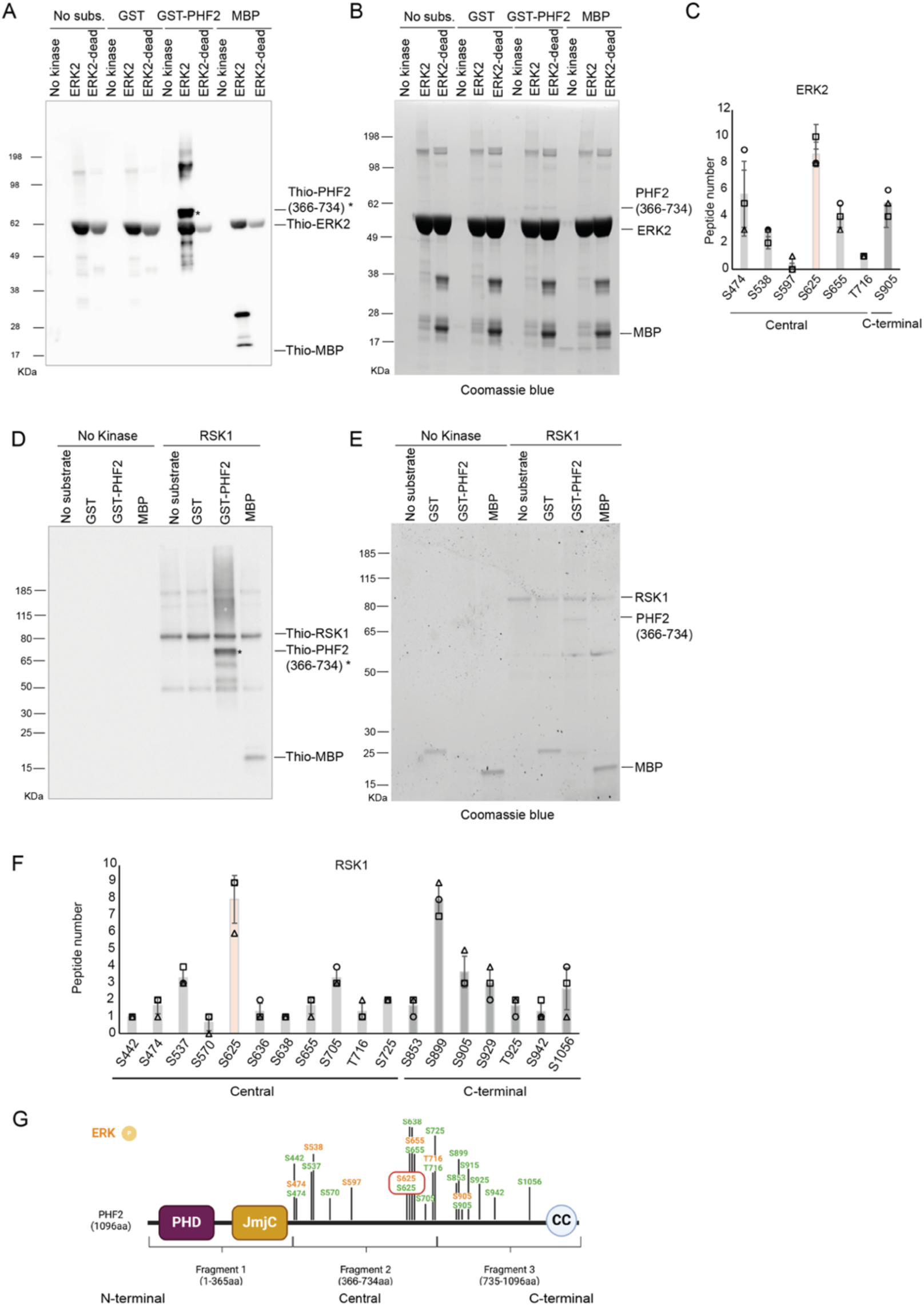
PHF2 is phosphorylated by ERK2 and RSK1. (A) Thiophosphorylation assay combining active ERK2 with GST-tagged PHF2 central fragment confirmed phosphorylation of PHF2 (*), known ERK2 substrate MBP and ERK2 auto-phosphorylation, while negative controls with no kinase or substrate lacked phosphorylation, (B) protein loading control gel run in parallel stained with Coomassie Blue; (C) Number of distinct phospho-peptides with sites phosphorylated by ERK2 across PHF2 detected by Mass Spec.; (D) Thiophosphorylation assay combining active RSK1 with GST-tagged PHF2 central fragment confirmed phosphorylation of PHF2 (*), (E) protein loading control gel run in parallel stained with Coomassie Blue; (F) Number of distinct phospho-peptides sites phosphorylated by RSK1 across PHF2 detected by Mass Spec; (G) Schematic PHF2 protein with domains (PHD, JmjC, CC (Coiled Coil) and summary phosphorylation sites mediated by ERK2 and/or RSK1 identified by mass spectrometry. Ser625, detected by phosphoproteomics, outlined in red (and in pink in (C) and (F)). Mass spectrometry represents 3 independent experiments for each PHF2 fragment with ERK2 and RSK1.

As RSK1 is a downstream effector of ERK and PHF2 contains candidate RSK phosphorylation motifs based on sequence inspection (R-X-X-S/T), additional thiophosphorylation assays using N-term His-HA-RSK1 aa1-735 were carried out. As for ERK2, RSK1 did not thiophosphorylate the N-terminal PHF2 fragment (Figure S6), while the central (Figures 3D, E) and C-terminal fragments (Figure S7) exhibited clear bands, consistent with RSK1-dependent thiophosphorylation. Mass spectrometry analysis of RSK1-phosphorylated central and C-terminal PHF2 fragments identified multiple phosphorylation sites across both regions (Figure 3F). These data establish PHF2 as a direct ERK2 and RSK1 substrate in vitro, with the most readily detected phosphorylation sites for ERK at S625 and S474 and RSK1 at S625 and S899 (Figures 3C, F), suggesting that these may be the major sites of PHF2 phosphorylation by ERK and RSK. Notably, both kinases fail to phosphorylate the N-terminal region of PHF2, which contains the PHD and JmjC domains that mediate DNA binding and demethylase activity, respectively (Figure 3G)^127,128^. However, this does not exclude regulation of these functions by ERK or RSK1, as demonstrated for AMPK phosphorylation of S655, which enhances PHF2 demethylase activity^125^ a site which we show can also be phosphorylated by ERK2 and RSK1 (Figures 3C, F).

### PHF2/KDMC7 loss impacts NMP differentiation and increases H3K9Me3 levels in hESCs

The discovery of multiple ERK2 and RSK1-dependent phosphorylation sites across PHF2 indicated that investigation of their functional significance was not amenable to a simple site-specific mutagenesis approach. We therefore first investigated PHF2 function using an siRNA knockdown (KD) approach in NMPs. The NMP cell state is transient in vitro, and to effectively target these cells while allowing sufficient time for knockdown to take place, hESCs were transfected with siRNAs targeting *PHF2* or a scrambled siRNA control and allowed to recover before undergoing NMP differentiation (Figure 4A). In comparison with the control, reduction in *PHF2* transcripts (confirmed by qPCR, Figure 4B) led to increased *BRA* and reduced *PAX6* levels, while expression of *SOX2* and the mesodermal progenitor marker *TBX6* were not significantly changed (Figure 4C). These findings suggest that following *PHF2* knockdown, NMPs co-expressing *BRA* and *SOX2* can still form, but there is a tendency to retain *BRA* expression while neural differentiation is not advanced. This suggests that *PHF2* is required for differentiation of NMPs.

**Figure 4.**
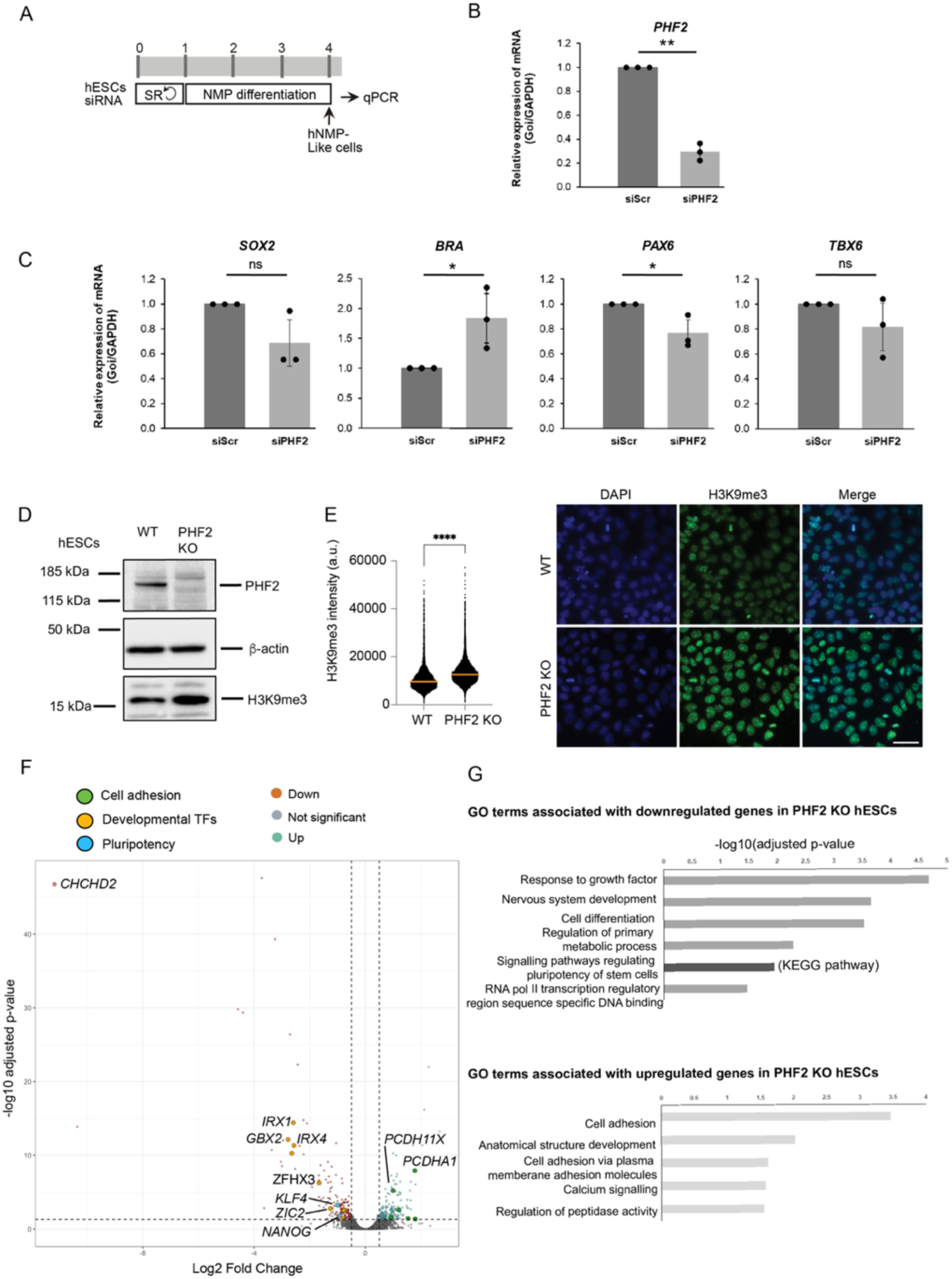
PHF2 loss attenuates NMP differentiation and alters gene expression and chromatin state in hESCs. (A) siRNA introduction strategy; hESCs were transfected siRNAs for *PHF2* or scrambled (*Scr*) control, allowed to recover for 24h and subjected to NMP differentiation before analysis by qPCR to: (B) confirm *PHF2* knockdown (KD) and (C) assess *BRA, PAX6, SOX2* and *TBX6* transcript levels following *PHF2* KD (t-test) (n=3 biological replicates; PCR data Supplementary data 1); (D) Western blots confirming PHF2 loss and increased H3K9me3 in *PHF2* KO hESCs compared with wildtype WT (representative of 4 biological replicates, Figure S8, Supplementary data 4); (E) Quantitative image-based cytometry (QIBC) analysis showing mean intensity of H3K9me3 in WT and PHF2 KO hESCs (representative of 4 biological replicates one sample t-test, Figure S9, Supplementary data 5); (F) Volcano plot RNASeq comparison of WT and PHF2 KO hESCs; (G) Gene Ontology for upregulated and downregulated genes in *PHF2*-KO hESCs; (Gene lists and Gene Ontology Supplementary data 6).

As siRNA-mediated KD is only partial, we next investigated the consequences of full PHF2 loss, employing a stable gene disruption strategy using CRISPR-Cas9 to knockout *PHF2* in hESCs, confirmed by Sanger sequencing and Western blot (Figure 4D). As PHF2 functions as a histone demethylase ^128,129^, we further assessed whether its loss impacted chromatin state. Consistent with reduced demethylase activity, we detected increased H3K9me3 levels in *PHF2* knockout (KO) hESCs by Western blot (Figures 4D, S8, Supplementary data 4) and quantitative immunofluorescence using ScanR (Figures 4E, S9, Supplementary Data 5). We then used bulk RNA sequencing to identify transcriptomic changes accompanying an increase in this repressive histone mark in *PHF2* KO hESCs. This included top downregulated gene *CHCHD2*, associated with attenuated TGFβ/SMAD4 signalling and neural differentiation^130,131^ (Figure 4F). Downregulated genes were enriched for the KEGG term “signalling pathways regulating pluripotency of stem cells” (e.g. *NANOG*, *KLF4*, *ZFHX3, NODAL*) and a range of Gene Ontology (GO) terms, including “Response to growth factor” (e.g. *SMAD7*, *FGF19*, *RBPJ, ERBB2*) and “Nervous system development” (e.g. neural progenitor-associated transcription factors *GBX2, IRX1, IRX4, SATB2, ZIC2*) (Figures 4F, G, Supplementary Data 6). In contrast, up-regulated genes included many associated with GO terms relating to “Cell adhesion” (including eight members of the calcium-dependent proto-cadherin family clustered on human chromosome 5q31, and tight-junction integral proteins Claudin-3 and -4^132^, “Anatomical structure development” (including three collagen-encoding genes, as well as “Cell metabolism-related” genes, such as glutamate transporters *SLC17A7* and *SLC2A10* and nutrient-sensing complex component MLX); and several calcium ion binding proteins (Figures 4F,G, Supplementary Data 6). These functional studies suggest that PHF2 activity is required for NMP differentiation and for hESC maintenance as well as neural differentiation. Moreover, reduced neural progenitor gene expression in NMPs and in hESCs (accompanied by increased H3K9me3 levels) in PHF2 KD and KO conditions suggest a regulatory logic whereby PHF2 demethylase activity is required for expression of these neural genes. As NMP exposure to MEKi promotes neural differentiation and results in dephosphorylation of PHF2, this further suggests that this dephosphorylation promotes its demethylase activity.

## Discussion

Despite evidence that decline in FGF-ERK signalling in neuromesodermal progenitors promotes neural differentiation, knowledge of the molecular events that mediate this transition is lacking. This phosphoproteomic dataset generated following acute MEK1/2 inhibition provides insight into phosphorylation changes as differentiation is initiated. These data show that MEK1/2 inhibition resulted in dephosphorylation of a specific set of sites, without altering protein abundance. Moreover, many of the significantly altered phosphosites matched consensus motifs for ERK or its downstream effector RSK. Notably, we found dephosphorylation of ubiquitously expressed proteins, including cytoskeletal components, transcriptional repressors and a sodium-hydrogen exchanger, which would not have been identified by transcriptomic or conventional proteomic profiling of NMPs, underscoring the value of a phosphoproteomic approach. Together these findings identify known and potential new ERK and RSK phosphorylation sites and substrates, including multiple H3K9 methylation regulators. Using biochemical approaches, we demonstrate the value of this dataset, establishing the histone lysine demethylase PHF2/KDM7C as an ERK and RSK substrate in vitro, and together with loss-of-function studies, identify a potential mechanistic link between FGF-ERK signalling and chromatin-modification that mediates cell fate decisions. These phosphoproteomic data constitute a unique resource for uncovering how ERK-signalling decline configures the groundworks for differentiation and inform our understanding of how differentiation is initiated.

### Differentiation groundworks directed by ERK-signalling decline Cell shape and motility

Neural differentiation of NMPs involves acquisition of neuroepithelial characteristics involving changes in cytoskeletal organisation. Neural progenitor cells elongate to mediate convergent extension and undergo apical constriction as a prelude to neurulation^133^; consistent with this numerous changes in phosphorylation of actin and microtubule regulators were identified. Such reconfiguration of epithelial shape is accompanied by onset of IKNM characteristic of the pseudostratified neuroepithelium and these data identify dephosphorylation of key IKNM mediators, SHROOM3^81,82^, TACC2^83^ as potential regulatory mechanisms. Neural differentiation of NMPs also involves loss of mesodermal potential. A prelude to mesoderm differentiation is an EMT, initiated by loss of cell-cell adhesion leading to cell delamination and motility as mesenchymal cells are formed. These data identify dephosphorylation of a predicted RSK site on PALLD (a protein required for adherens junction formation and cell-cell adhesion in other contexts^73,74^), as a potential mechanism that restrains EMT initiation. Furthermore, cell motility may be abrogated by dephosphorylation of MYPT1 at the validated RSK site S507^80^. The dephosphorylation and subsequent nuclear translocation of established ERK/RSK regulated transcriptional repressors (CIC and ERF, see below) further leads to inhibition of ETS factors that drive expression of EMT transcription factors, such as ZEB2^113^, indicating that arrest of mesodermal differentiation operates at multiple levels as FGF-ERK signalling declines.

### Cell cycle lengthening

The cell cycle lengthens as NMPs become neural progenitors^45,134^ and these data identify dephosphorylation in multiple proteins that regulate cell cycle progression, including E3 ligases in ubiquitin and ubiquitin-like systems and transcriptional repressors. Several E3 ligases regulate cell cycle phase transition: UFL1/MAXER controls G1-S by anchoring CDK5RAP3 in the ER and inhibiting its promotion of *CYCLIND1* transcription^135,136^; and ZC3HC1/NIPA regulates G2-M, with ERK2 phosphorylating and inactivating NIPA-mediated degradation of CYCLINB1 allowing its accumulation and so facilitating mitotic entry^137,138^, BTRC/β-TrCP regulates CDC25A abundance during S-phase and G2^139^, and TRIM33 targets nuclear β-CATENIN for degradation and so reduces WNT-driven cell proliferation^140^. Although TRIM33 S1119 identified here is a validated RSK site^141^, the significance of the dephosphorylation of sites identified in these other E3 ligases have yet to be determined. Importantly, TRIM33 S1119-mediated attenuation of WNT/β-CATENIN signalling in NMPs would also impact mesoderm specification, as this pathway induces transcription of mesodermal genes including *BRACHYURY/T.* Decreased WNT-signalling may also be achieved by the dephosphorylation observed of the transcriptional repressor HMGXB4, a gene reported to interfere with β-CATENIN-induced transcriptional responses^114^.

The dephosphorylation of transcription factors CIC and ERF at validated ERK or RSK sites identified here results in their repression of *ETS* factors^104,107^ ; which not only promote EMT transcription factor expression but also drive proliferation via CYCLIND1^142^ and cMYC^143^. Moreover, ERF directly represses *MYC* transcription^144^, while its phosphorylation by ERK promotes progression through G1^108^. CIC further represses transcription of Hippo pathway component *YAP1*, decreasing YAP1 levels and so cell proliferation^106^. The HLH differentiation inhibitor ID3 acts by sequestering bHLH proteins^115^ and its dephosphorylation at S5 is reported to promote G1-S cell cycle progression^116^. This site is known to be phosphorylated by CDK2, which mediates the G1-S transition, a condition that also inhibits ID3-bHLH heterodimers^116^. However, as S5 lies within a proline-directed motif it is also consistent with phosphorylation by ERK, raising the possibility that ERK and CDK2 kinase activities converge or compete at this site. ID3 S5 dephosphorylation following MEK1/2 inhibition in NMPs may thus reflect reduced ERK signalling and/or altered CDK2 activity and potentially promote differentiation by coordinating entry into S-phase and the engagement of bHLH transcription factors that drive the neural differentiation programme.

### Attenuation of glycolytic cell metabolism

Importantly, mesodermal progenitors and NMPs rely on glycolysis-driven metabolism rather than oxidative phosphorylation, which characterises differentiating neural progenitors ^145,32,36,95^. Glycolysis produces lactate and protons, which are actively excluded from cells by monocarboxylate transporters^146^, creating a higher intracellular(i) pHi, optimal for glycolytic enzyme activity^99,100^. This alkaline environment also facilitates β-CATENIN acetylation, stabilising and preventing its degradation, and so promoting mesodermal cell fate^35^. Our data here identify dephosphorylation of the ubiquitously expressed sodium-hydrogen anti-porter SLC9A1/NHE-1 at a validated RSK site S703, phosphorylation of which is required for proton export^96,97^. This indicates a rapid link between growth factor signalling and control of pH in NMPs and raises the possibility that an early response to declining FGF-ERK-signalling is a lowering of pHi due to dephosphorylation/inactivation of SLC9A1/NHE1. Such acidification of pHi would reduce glycolytic enzyme function and so may initiate transition towards oxidative phosphorylation. Furthermore, SLC9A1/NHE1 activity contributes to extracellular acidification (low pHe) characteristic of the highly glycolytic cancers, activating extracellular-matrix-degrading enzymes that promote EMT (e.g.^147,148^). SLC9A1/NHE1 dephosphorylation at S703 may therefore abrogate cell behaviour as well as cell metabolism characteristic of NMPs and mesoderm progenitors (alongside a pH-independent role in cell shape regulation ^149,150^). Indeed, the regulation of SLC9A1/NHE1 phosphorylation by ERK/RSK1^151^ and so intracellular and extracellular pH appears to lie at the fulcrum of NMP cell fate specification; with loss of this SLC9A1/NHE1 function also prolonging the cell cycle, extending S-phase and delaying G2/M transition in multiple cell types^152,153^; cell cycle changes that align with the lengthened neural progenitor cell cycle^45,134^.

### Epigenetic regulation

A central challenge in developmental biology is to understand how lineage-specific transcriptional programmes are engaged and this involves the regulation of chromatin accessibility. Here we found a striking dephosphorylation of multiple regulators of the gene-silencing histone mark H3K9me3, suggesting robust regulation of this chromatin modification downstream of ERK. This includes the H3K9 demethylase PHF2, which we demonstrated is a ERK2 and RSK1 substrate in vitro, providing a potential mechanistic link between FGF-ERK signalling dynamics and chromatin-mediated control of cell fate decisions. The reduction in neural progenitor gene transcription in *PHF2* KD in NMPs and KO hESCs further suggested a requirement for PHF2 for neural differentiation, while elevated H3K9me3 in PHF2 KO hESCs confirmed loss of demethylase activity. These findings are consistent with previous work showing that *PHF2* depletion in neural stem cells increased H3K9me2 and H3K9me3, reduced expression of cell-cycle and DNA-replication genes, but also caused R-loop accumulation, DNA damage and cell-cycle arrest^50^. Our findings extend a role(s) for PHF2 to an earlier developmental transition involving emergence of neural progenitors from human NMPs. Recent evidence further indicates that PHF2 regulates H3K9 methylation at pericentromeric heterochromatin boundaries and is required to maintain heterochromatin silencing and genome stability in neural stem cells^154^. The elevated global H3K9me3 detected in our PHF2-null hESCs may therefore reflect broader disruption of H3K9 methylation balance and chromatin organisation, in addition to changes at individual developmental gene promoters.

As exposure of NMPs to MEKi dephosphorylates PHF2 and promotes neural differentiation, our findings suggest a regulatory logic whereby PHF2 dephosphorylation promotes its demethylase activity, removing H3K9me3 and augmenting accessibility of differentiation genes for transcription. Previous studies have established PHF2 as a chromatin regulator responsive to phosphorylation. PKA-dependent phosphorylation of PHF2, mainly at S1056, promotes the formation of the PHF2-ARID5B complex and its recruitment to target promoters, where it removes repressive H3K9me2^123^. Similarly, AMPK-dependent phosphorylation of PHF2 at S655 enhances its demethylase activity^125^. Notably, we identified S655 as an ERK2-phosphorylated site in vitro, suggesting that PHF2 integrates distinct signalling inputs through competing or context-dependent phospho-regulation events. ERK/RSK-dependent phosphorylation may also regulate further PHF2 properties, including its catalytic activity, chromatin recruitment, interaction partners, stability or target specificity. Different ERK or RSK sites may further exert opposing or combinatorial effects. Moreover, PHF2 has functions beyond its demethylase activity^50,154,155^, which include cohesin-dependent regulation of DNA replication^156^ and PHD domain (H3K9me2/3 binding)-dependent rDNA transcription inhibition^129^ and E3 ubiquitin ligase activity^157^. Conditional multisite mutagenesis, together with analysis of PHF2 chromatin occupancy, is now required to uncover the function of ERK and RSK phosphorylation sites on PHF2 in NMPs and to dissect the consequences of their dephosphorylation for differentiation progression.

### Identifying core differentiation mechanisms

These data may identify core conserved mechanisms that serve to configure the groundworks for differentiation; it is likely that ERK/RSK phosphorylation of ubiquitously expressed proteins detected here (e.g. MYPT1, CIC, ERF, SLC9A1/NHE1, each dephosphorylated at validated phospho-sites) will operate in other regions of the developing embryo during emergence of the vertebrate body plan where FGF-ERK driven tissue primordia expansion is succeeded by differentiation as such signalling declines. It will be interesting to assess whether the ERK/RSK phosphorylation of PHF2 also operates to suspend differentiation in such expanding cell populations during development.

### Limitations of this study

- This phosphoproteomic NMP profile is limited by the constraints of TiO2-mediated phosphorylation detection, which recovers pSerine at higher rates that pThreonine and pTyrosine. This reflects the natural greater abundance of pSerine, but also higher steric hinderance of pThreonine and pTyrosine in binding to the TiO2 lattice and related greater loss of pThreonine and pTyrosine-containing peptides in washes to remove non-phosphorylated peptides^158^: this may account for below significance detection of dephosphorylated some proteins, e.g. ERK1, ERK2, CDK2 and ZEB2 in this dataset and (see Shiny App).
- The potential influence of culture conditions on in vitro-generated hNMPs is a further limitation. The data implicated insulin-mediated GLUT4 glucose transport in human NMP metabolism, which may be consistent with FGF-driven glycolytic metabolism reported in amniote embryo NMPs, mediated by GLUT1 and 3 glucose transport^38^. However, in vitro-generated hNMPs are potentially influenced by insulin (and glucose) in culture medium. In vivo evidence is required to substantiate a role for ERK regulation of GLUT4 transport in endogenous NMPs; in support of this scRNA-seq data from Carnegie Stage 12–16 human embryos include a subset of “somite-NMPs” that express GLUT4, while GLUT1, 3 and 8 are more broadly detected in somite-NMPs^159^.
- This study identified phosphorylation sites in 80 proteins rapidly impacted by MEK inhibition in hNMPs and through motif analysis, potential responsible kinases; to the best of our knowledge only 16 of which are validated ERK or RSK substrates (Supplementary data 3). We validate PHF2 as a ERK2 and RSK1 substrate by in vitro kinase assays and mass spectrometry, but validation of predicted kinase substrates is further required in vivo along with detailed investigation into the mechanisms by which phosphorylation regulates substrate protein function.
- Acute exposure to MEKi, deployed to identify potential ERK/RSK substrates, might limit the extent to which this dataset reflects the consequences of the gradual ERK-signalling decline cells experience in the elongating embryonic body axis. This short exposure captured many phosphorylation changes in cytoplasmically localised proteins but did not detect some known ERK nuclear targets, such as ETS factors (e.g. ETS1 and ELK1 dephosphorylations were below significance, see Shiny app). This is consistent with MEKi blocking ERK phosphorylation in the cytoplasm and the rapid impact of ERK activity on cytoskeletal proteins^78,79^, while active ERK already in the nucleus can be retained for several hours and relies on regulated dephosphorylation by nuclear phosphatases^160,161,162^. Nevertheless, this suggests that the initial consequence of ERK signalling decline in the elongating body axis involves cytoplasmic substrates. This phosphoproteomic dataset indicates that this would involve altered cell shape, adhesion and behaviour including cell cycle progression, as well as lowered pH and so attenuation of glycolytic metabolism, with later dephosphorylation of transcription factors in the nucleus, and still later transcriptional consequences. These phosphoproteomic data may thus reveal how dephosphorylation of ERK progressively re-configures NMPs for neural differentiation. It would be interesting to determine how temporal differences in cytoplasmic and nuclear ERK activity are reflected in response to pulsatile and threshold levels of ERK activity^163,164^, with recent work further demonstrating distinct signalling threshold responses at the level of the phosphoproteome^165^.

## Methods

### Key Resources Table

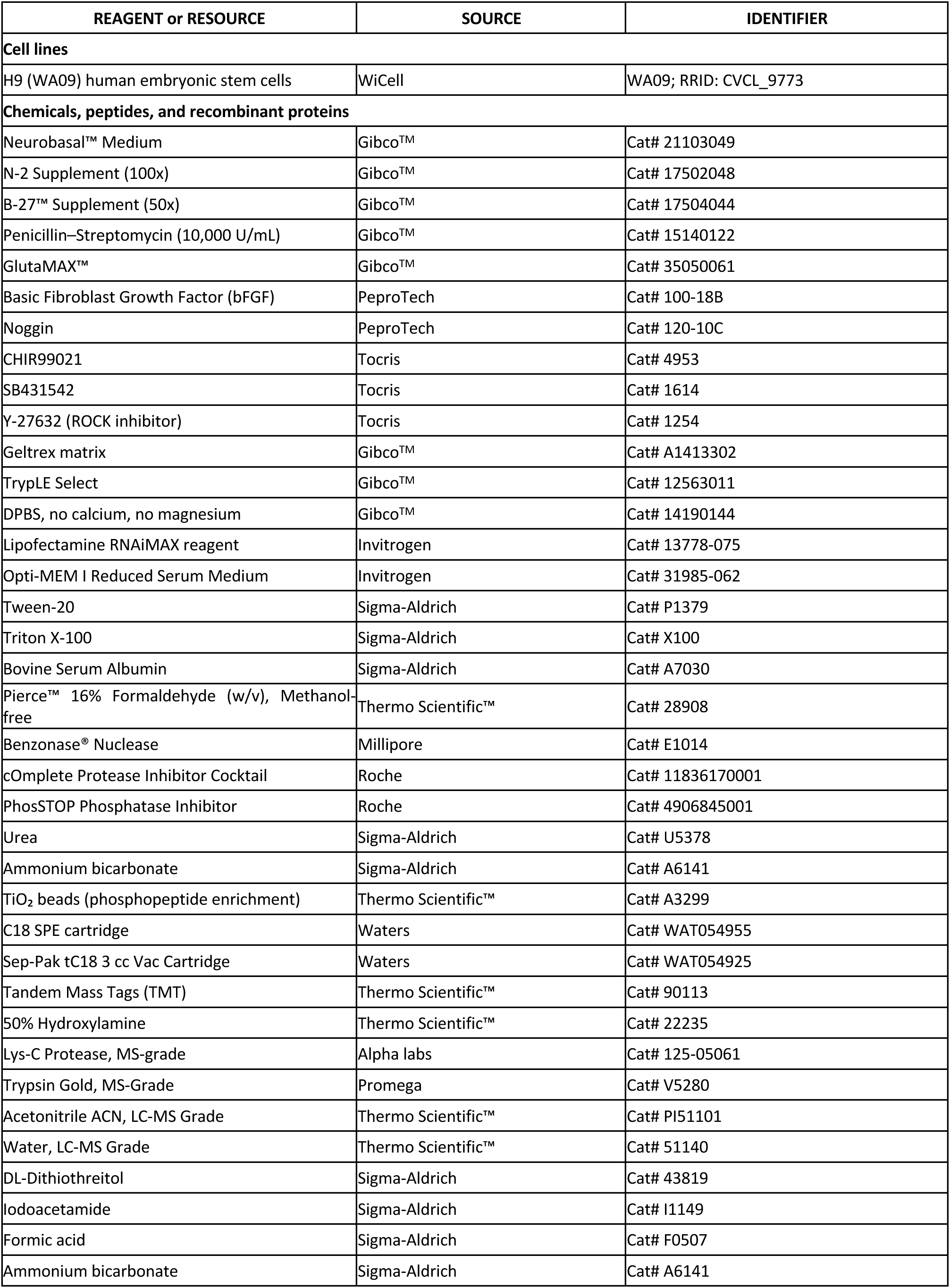
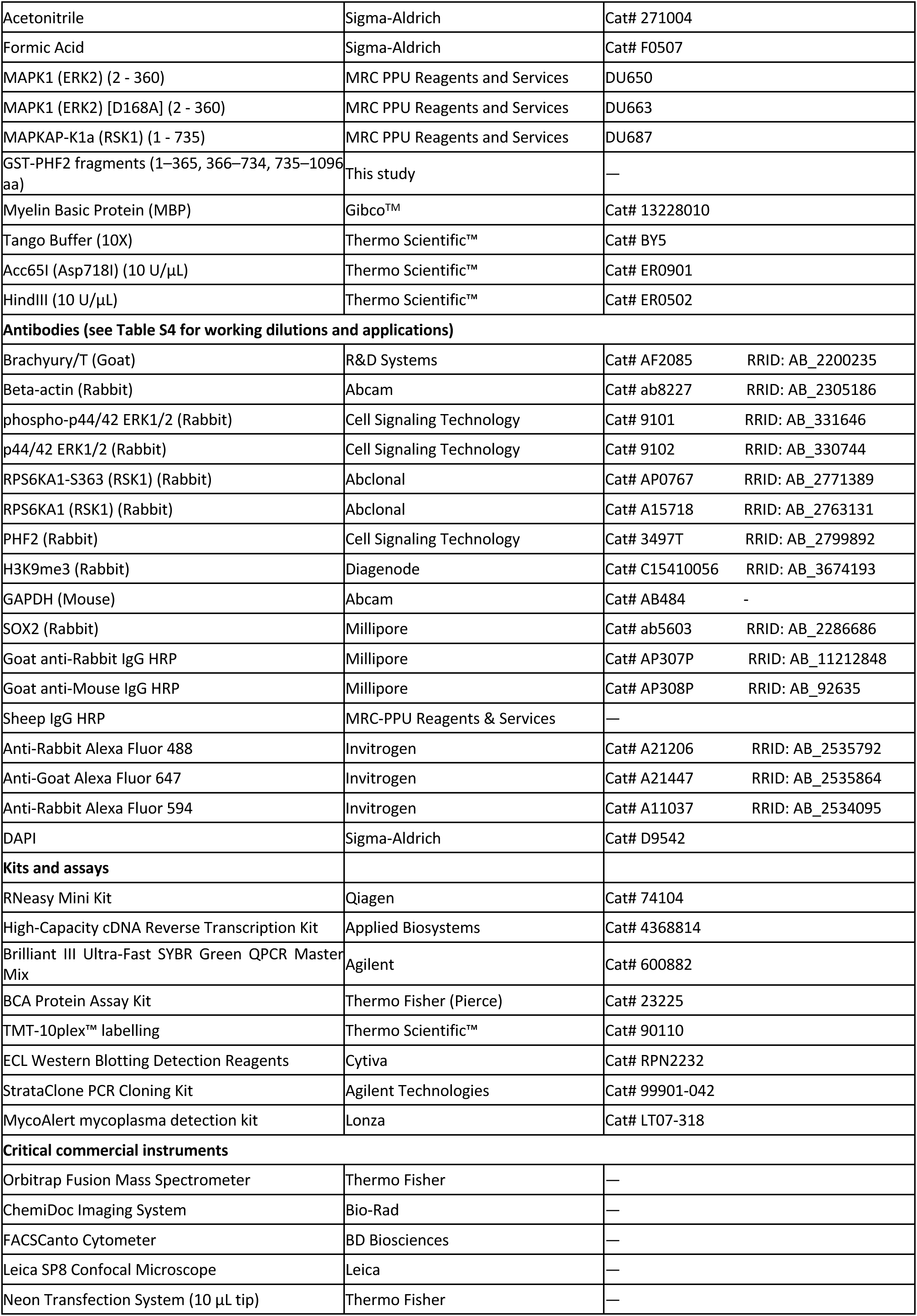
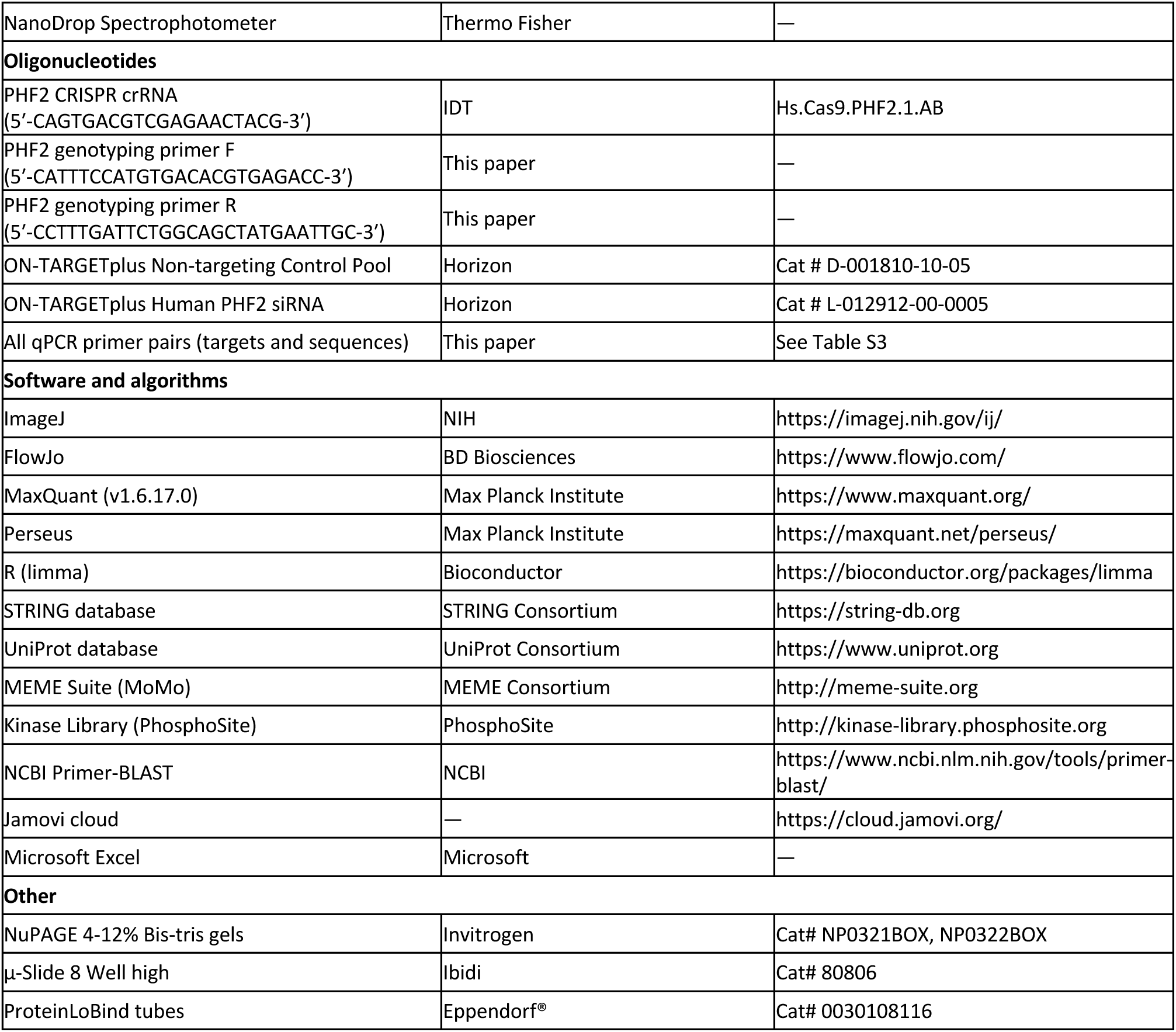

### Human ESCs

The hESC line H9 (WA09) was obtained from WiCell, along with documentation confirming cell identity. STR DNA profiling for H9 (WA09) further validated the identity of this line in our laboratory. The cell line was expanded and banked on arrival. Prior to experiments, a representative vial was thawed and tested for viability, and cultures were tested to confirm sterility and absence of mycoplasma contamination. Sterility testing was performed by directly inoculating the conditioned medium into tryptone soya broth; no contamination was observed. Mycoplasma testing was carried out using the MycoAlert mycoplasma detection kit, and absence of contamination was further confirmed by DAPI staining of fixed cultures. We confirmed that the cell lines used in this study were free of mycoplasma and other microorganisms. H9 (WA09) hESCs were supplied at passage 24. Upon thawing, cell banks were prepared at passage 29. For experiments, the cells were used between passages 29 and 50.

### hESC culture and differentiation

hESC (H9) were maintained as feeder-free cultures in TeSR medium (supplemented with 30 ng/mL bFGF and 10 ng/mL Noggin on Geltrex matrix-coated plates (10 μg/cm^2^) and enzymatically passaged using TryPLE Select. During passaging, cultures were supplemented with 10 μM Y-27632 (Rho kinase inhibitor). For differentiation assays, hESCs were seeded at 40,000 cells/cm^2^ with TeSR medium (Human Pluripotent Stem Cell facility, Faculty of Life Sciences, University of Dundee) supplemented with 10 μM Y-27632 on a Geltrex-coated plate (20 μg/cm^2^) (6-well plates and Ibidi chambers for imaging). Cells were then differentiated for 3 days in N2B27 supplemented with 3 µM CHIR99021 and 20 ng/mL bFGF for 48 hours, followed by the addition of 0.5 μM LDN193189 and 10 ng/mL SB431542 for an extra 24 hours to generate NMP-like cells (after ^49^). All work with hESCs was undertaken with the approval of the UK Stem Cell Bank steering committee (license number SCSC14-29). For MEK inhibition experiments, cells were treated at day 3 of differentiation, corresponding to the NMP-like stage. Cultures were exposed to the MEK1/2 inhibitor PD0325901 in DMSO (3 µM) for 3 hours or an equivalent volume of DMSO vehicle control. Five independent biological replicates, derived from separate NMP differentiations from hESCs, were collected for downstream phosphoproteomic and total proteome analyses, as well as flow cytometry and RNA extraction for qPCR.

### Quantitative total and phospho-proteomics

Quantitative total proteome and phosphoproteomic analyses were performed as described in ^166^. A single protein lysate was generated from each biological replicate and subsequently divided for total proteome and phosphoproteome workflows (described below). Raw data are available at PRIDE data repository, dataset PXD069446.

### Protein extraction and digestion

NMP cells were washed in PBS and lysed in urea lysis buffer (8.5 M urea and 50 mM ammonium bicarbonate (pH 8.0) supplemented with protease inhibitors). Benzonase® endonuclease was added at a 1:100 dilution to hydrolyse nucleic acids. Samples were transferred to a Thermomixer (600 rpm) at room temperature for 15 minutes. The samples were then sonicated using the probe sonicator SONICS Vibra Cells for two 30-second rounds with an amplitude of 70%. The lysates were centrifuged at 16,000 rpm for 10 minutes at 4 °C, and supernatants were collected. Cell lysates were denatured by incubating the samples at 37 °C for 30 minutes, shaking at 600 rpm. Following centrifugation, iodoacetamide was added to a final concentration of 10 mM, and samples were incubated in the dark with shaking for 15 minutes. Protein concentration was determined by the bicinchoninic acid (BCA) Protein Assay Kit. After protein quantification, 10 mg of protein was aliquoted for phosphoproteomic analysis and 200 µg for total proteomic analysis. Samples were supplemented with extra lysis buffer to have the same volume in all samples. DTT was added to a final concentration of 5 mM. Next, Lys-C was freshly prepared before use and added at a ratio of enzyme to protein of 1:200. Samples were left shaking for 4 hours at 30 °C. After 4 hours of incubation, the samples were diluted with 50 mM Tris-HCl (pH 8.0) until a final concentration of urea of 1.5 M was achieved. Subsequent digestion was performed by adding trypsin (Promega) from a freshly prepared solution at a ratio of enzyme to protein of 1:50. The samples were then incubated in a Thermomixer shaking at 800 rpm at room temperature overnight. Trypsin digestion was quenched by adding trifluoroacetic acid (TFA) to a final concentration of 1%, followed by centrifugation. The quenched lysates were desalted using a C18 SPE cartridge. At this stage, samples designated for total proteomic analysis proceeded directly to TMT labelling. Samples designated for phosphoproteomic analysis were dried by vacuum centrifugation and subjected to phosphopeptide enrichment as described below.

### Phospho-peptide enrichment

Following digestion and desalting, dried peptide samples corresponding to 10 mg protein input were processed for TiO₂-based phosphopeptide enrichment. Fresh buffers were prepared: binding buffer (50% acetonitrile, 2 M lactic acid), washing buffer (50% ACN, 0.1% TFA), elution buffer I (10% ammonia) and elution buffer II (50% ACN/5% ammonia). The required amount of TiO₂ beads was weighed and transferred into an Eppendorf tube, and 1 mL of binding buffer was added. The TiO₂ slurry was left for 5 minutes, followed by centrifugation, and the supernatant was removed. Beads were resuspended with binding buffer and aliquoted into a fresh tube. Then, 1 mL of binding buffer was added to the peptide sample and left to shake for 5 minutes. Samples were centrifuged, and the supernatant was transferred into the labelled tube containing TiO₂ beads. The mixture of the peptide sample with TiO₂ beads was incubated for 45 minutes with agitation. Tubes were centrifuged, and the supernatant was removed. After washing the beads with binding buffer, the TiO₂ pellet was further washed with washing buffer. Phosphopeptides were eluted from the TiO₂ beads using 10% ammonia. The eluate was snap-frozen on dry ice and dried by SpeedVac. Before starting, the C18 centrifuge column was activated with acetonitrile and equilibrated with 0.1% TFA. The phosphopeptide suspension was loaded into the column and centrifuged. The flow-through was reloaded onto the column and centrifuged again. Samples were then snap-frozen and dried by SpeedVac and stored at -80 °C until TMT labelling.

### TMT labelling and peptide fractionation

For both total proteome (200 µg input) and TiO₂-enriched phosphopeptide samples, TMT-10plex™ labelling (Thermo Scientific™) was performed as follows: Once thawed, anhydrous acetonitrile was added to the TMT-10plex™ reagents. The appropriate TMT reagent was added to each sample. All TMT-labelled samples were then combined into a new tube and dried by vacuum centrifugation. After conditioning and equilibrating the Sep-Pak C18 cartridge, the samples were loaded onto the cartridge. After washing with 0.1% formic acid twice, samples were eluted with 80% ACN/0.1% formic acid using a gentle vacuum. Samples were snap-frozen and vacuum-dried. Samples were resuspended in high-pH buffer (10 mM ammonium formate, pH 10) and collected in a 96-well plate. They were fractionated with the addition of 1 nmol of casein digest for 1 hour, and the collected fractions were combined into a single sample. Samples were snap-frozen and vacuum-dried. After conditioning and equilibrating another C18 column (with ACN and 0.1% TFA), the resuspended samples (in 1% TFA) were loaded onto the column. The column was washed with 0.1% formic acid, and samples were eluted with 80% ACN/0.1% formic acid into a clean tube. Samples were snap-frozen and vacuum-dried. Samples were resuspended with 0.1% formic acid, and peptide concentration was quantified using a Nanodrop spectrophotometer (protein assay, λ = 224 nm). Then, 4 μL of peptide solution was aliquoted into an MS vial, topped up with 0.1% formic acid to a final volume of 20 μL. Finally, 2 μg of peptide was injected into the MS analysis using the FT-FT (HCD-OT-MS2) method.

### Proteomic data processing and statistical analysis

Raw data acquired on the Orbitrap Fusion were processed using MaxQuant for peptide identification and TMT-based quantification. The resulting protein intensity tables were analysed in Perseus for data filtering and exploratory analysis. Log_10_-transformed intensities were filtered to remove contaminants and reverse hits, and the following filtering criteria were applied: Razor + unique peptides > 2 for proteins and localisation probability > 0.75 for phosphorylation sites.

Phosphorylation sites and proteins from the total proteome were compared. A total of 6029 phosphorylation sites without a matched protein and 6505 sites matching more than one protein were identified, representing approximately 34% of all phosphorylation sites that could not be assigned to a single protein. The differential abundance analysis of the total proteome did not identify any significantly changing proteins at a false discovery rate (FDR) threshold of 0.05. Taking both the ambiguous site-to-protein matching and the absence of differentially abundant proteins into account, normalisation to the total proteome was not performed. Instead, phosphorylation site intensities were normalised to the median of each sample. Differential abundance analysis was performed using the R package *limma* ^58^, which applies a moderated t-test by borrowing information across all peptides. P-values were adjusted for multiple tests using the Benjamini-Hochberg method, and an FDR < 0.05 threshold was applied to find significantly changing phosphorylation sites.

Functional classification was performed by assigning an overarching function to each identified protein using the UniProt reference database (www.uniprot.org). The STRING platform (www.string-db.org) was used to generate protein–protein interaction networks based on evidence from the literature and curated databases. Kinase family prediction for identified phosphorylation sites was performed using the Kinase Library resource (https://kinase-library.phosphosite.org/kinase-library/). This platform ranks candidate kinases based on in vitro kinase assay data and amino acid sequence preferences surrounding phosphorylation sites (Johnson et al., 2023). The top 10-ranked kinase families were considered, and a kinase family was assigned when three or more kinases from the same family were represented among the top predictions.

### Protein extraction for Western blotting

hESCs were harvested using lysis buffer (250 mM NaCl, 50 mM HEPES, 0.50% NP40, 10% Glycerol, PhosSTOP™ phosphatase inhibitor tablet and Complete Protease Inhibitor Cocktail Tablet). The protein lysate was collected in a tube and incubated on ice for 20 minutes, followed by centrifugation at 14,000 rpm for 30 minutes at 4 °C. Protein concentration was determined using the BCA Protein Assay according to the manufacturer’s directions. Concentrations were calculated using a standard bovine serum albumin (BSA) protein curve.

### Immunoblotting

Proteins were resolved on pre-cast gels (NuPAGE 4-12% Bis-Tris gel). Gels were run at 150V for 90 minutes in NuPAGE MOPS SDS Running Buffer, with NuPAGE Antioxidant added to the inner chamber. Gels were transferred at 250 mA for 75 minutes in NuPAGE Transfer Buffer onto a 0.45 μm PVDF membrane. Membranes were stained with Ponceau solution to verify protein transfer and loading and were cut when appropriate for parallel probing. Blocking was done with 5% bovine serum albumin (BSA, heat shock fraction, pH 7) on TBST for 1 hour. Primary antibodies (listed in the Key Resources Table and concentrations listed in Table S4) were incubated overnight at 4 °C, followed by three 10-minute washes in TBST. Secondary antibodies (listed in the Key Resources Table; working concentrations provided in Table S5) were incubated for 1 hour at room temperature, followed by three 10-minute washes in TBST. After secondary antibody incubation, protein signals were analysed by chemiluminescence detection with ECL™ Western Blotting Detection Reagents and either on film or the ChemidocTM Imager (Bio-Rad). Quantifications were made within a linear range, using ImageJ to collect raw values. Microsoft Excel was used to normalise band intensities to the corresponding loading control.

### RNA extraction and quantitative reverse transcription–PCR for qPCR

RNeasy Mini® extraction kit was used for RNA extraction. Briefly, 350 μL of RLT lysis buffer was added per well; cells were scraped, and the lysate was collected into a tube. Samples were transferred to a column, washed with the appropriate buffers, and eluted in 30 μL of RNase-free water. During the extraction, on-column DNase digestion was performed using RNase-Free DNase Set to remove genomic DNA. Samples were incubated with a mixture of DNase I and RDD buffer for 15 minutes at room temperature before continuing with the RNA extraction protocol. RNA samples were quantified using a NanoDrop spectrophotometer. The high-capacity cDNA Reverse Transcription Kit was used for cDNA synthesis. For each reaction, 10 μL of RNA (containing a total of 2 μg of RNA) was mixed with 10 μL of the master mix (prepared according to the manufacturer’s protocol) and run in the thermal cycler (10 minutes at 25 °C, 2 hours at 37 °C, 5 minutes at 85 °C and left on hold at 4 °C). Brilliant III Ultra-Fast SYBR® Green QPCR Master Mix was used. For each reaction, 3 μL of cDNA (concentration: 1.2 ng/μg) was mixed with 7 μL of master mix. All gene-specific primers (listed in Table S3) were from Eurofins Genomics. Relative expression was calculated using the 2^−ΔΔCt method ^167^, normalising each gene of interest to the housekeeping gene GAPDH. Statistical analysis and graphical representation were performed with Prism GraphPad (t-test).

### Flow cytometry analysis of protein expression profile

Cells were harvested with TrypLE Select (5 minutes at 37 °C) and centrifuged at 300 x g for 3 minutes. The supernatant was removed, and cells were fixed with 4% PFA (1 mL of PFA per 2x10^6^ cells) for 10 minutes at room temperature, followed by quenching with 100 mM glycine in PBS. The cells were centrifuged at 300 x g for 3 minutes, and 500 µl of permeabilisation solution (0.5% Triton X-100 and 4% BSA in PBS) was added for 10 minutes at room temperature. Blocking was performed using 0.05% Triton X-100 and 4%BSA in PBS for 15 minutes at room temperature. Cells were washed with 2 mL of PBS and centrifuged at 300 x g for 3 minutes. The supernatant was discarded, and primary antibodies were added (listed in the Key Resources Table and concentrations listed in Table S4). Cells were incubated for 30 minutes at room temperature, followed by two washes with PBS containing 0.05% Tween-20 and 0.1% BSA, and centrifugation at 300 x g for 3 minutes. The secondary antibody (listed in the Key Resources Table, all used at a 1:5000 dilution) was added for 30 minutes at room temperature in the dark. Cells were washed with PBS containing 0.05% Tween-20 and 0.1% BSA and centrifuged at 300 x g for 3 minutes. Cells were resuspended in 500 μL of PBS and analysed in the BD FACSCanto™ flow cytometer. Data was analysed using FlowJo. Samples lacking primary antibody were used to define quadrant gates.

### Immunofluorescence

Cells were fixed with 4% PFA for 10 minutes at room temperature, followed by 5 minutes in cold methanol. Cells were then washed twice with PBS and stored at 4 °C before imaging. Cells were permeabilised with 0.1% Triton X-100 in PBS for 10 minutes and blocked with 4% BSA in 0.01% Triton X-100 in PBS for 1 hour. Primary antibody (listed in the Key Resources Table and concentrations listed in Table S4) incubation was performed overnight at 4 °C, followed by three 10-minute washes with PBS. Secondary antibody (listed in the Key Resources Table, all used at a final concentration of 4 μg/mL) incubation was performed for 1 hour at room temperature, followed by three 10-minute washes with PBS. In parallel, no primary control was run. Images were taken on a Leica SP8 confocal with 20× air or 63× NA 1.2 APO oil objectives. For imaging, cells were grown in Ibidi μ-Slide 8-well chambers.

### Quantitative Image Based Cytometry (QICB)

For QIBC cells were seeded from 10,000 to 20,000 cells/cm^2^ onto clear bottom black 96-well plates (Greiner), pre-coated with geltrex. At the end of each experiment, cells were fixed in 4% formaldehyde in PBS for 10 min, permeabilized with 0.1% triton in PBS for 10 minutes at RT. Cells were then washed in PBS, blocked with 4% BSA 0.1% triton in PBS and antibody detection was performed. H3K9me3 antibody (Ab176916) was incubated at 1:500 dilution O.N. at 4 ^0^C. For DNA staining, the cells were incubated with DAPI (2.5 ug/ml Thermo Fisher Scientific, 62248) for 30 min at RT. The cells were then washed twice in PBS-Tween, one time with PBS, and left in PBS at 4 ^0^C until imaging. Plates were imaged on Olympus Scan-R imaging system using a 20x objective. 25 fields per well were imaged. Single-cell fluorophore intensities were extracted using Scan-R analysis software. Single-cell fluorophore intensities were extracted using Scan-R analysis software. All data were subsequently visualised and statistically analysed in GraphPad Prism using one sample t-test.

### In vitro thiophosphorylation assay

Recombinant GST–PHF2 protein fragments (amino acids 1–365, 366–734 and 735–1096), generated for this project by the MRC Protein Phosphorylation and Ubiquitylation Unit (MRC-PPU) Reagents and Services (R&S), were incubated with recombinant ERK2 (GST-tagged ERK2 aa2-360, DU650 MRC PPU R&S) and RSK1 (N-term His-HA-RSK1 aa1-735, DU687 from MRC PPU R&S) kinases in Shokat buffer (25 mM HEPES, pH 7.5, 10 mM MgCl₂ and 0.5 mM DTT) in the presence of ATPγS (thiophosphate donor) in a final volume of 20 µL. Kinase and substrate mixes were prepared separately and combined, and reactions were incubated for 30 minutes at 30 °C. Reactions were quenched by the addition of EDTA (final concentration 20 mM), followed by alkylation with p-nitrobenzyl mesylate (PNBM) for 1 hour at room temperature in the dark. Reactions were stopped by addition of LDS sample buffer and boiling at 95 °C for 5 minutes. Thiophosphorylated proteins were detected by Western blot using a thiophosphate ester-specific antibody. Control reactions with no substrate or kinase, as well as GST only or myelin basic protein (MBP; used as a positive control for kinase activity), were included. A parallel SDS–PAGE gel was run and stained with Coomassie Brilliant Blue to assess protein loading (molecular weight indicators: PageRuler unstained and PageRuler plus prestained protein ladder (Thermofisher Product nos 26619 and 26614).

### In vitro kinase assay and in-gel digestion for mass spectrometry analysis

Recombinant GST–PHF2 protein fragments were incubated with ERK2 or RSK1 kinases in kinase buffer (50 mM Tris-HCl, pH 7.5, 1 mM EDTA, 100 mM MgCl₂ and 20 mM DTT) in the presence of ATP in a final volume of 20μl. Kinase and substrate mixes were combined and incubated at 30°C for 30 minutes. Reactions were terminated by addition of LDS sample buffer and boiling at 95 °C for 5 minutes. Samples from the in vitro kinase assay were resolved by SDS–PAGE, stained with Coomassie Brilliant Blue to visualise protein bands, and bands of interest were excised for in-gel digestion. Gel pieces were destained in 50 mM ammonium bicarbonate containing 50% acetonitrile, followed by reduction with 10 mM DTT and alkylation with 50 mM iodoacetamide in ammonium bicarbonate. After sequential washes and dehydration with acetonitrile, proteins were digested with trypsin (5 µg/mL) overnight at 37 °C. Peptides were extracted, dried, and resuspended in 1% formic acid. LC-MS and data analysis were performed at the MRC-PPU Mass Spectrometry Facility, University of Dundee, following their standard workflow. Mass Spectrometry data was acquired in data-dependent acquisition mode (DDA) using an Orbitrap Exploris 240 or Orbitrap Exploris 480. In each case MS1 spectra were acquired at a resolution of 60,000 mass/charge ratio (m/z) for a mass range of 375-1500 m/z. Ions with signal threshold ≥5000 were selected for MS2 analysis and fragmented using Higher-energy collisional dissociation (30%). Data was analysed using Proteome Discoverer v.2.4 and Mascot using MRC_Database_1 (>2000 sequences) (2,110 sequences; 1,374,911 residues). Parameters used were the following: Variable modifications: Oxidation (M), Dioxidation (M), Phospho (STY); Fixed modifications: Carbamidomethyl (C), Enzyme: Trypsin/P, Maximum missed cleavages: 2, Precursor tolerance: 10ppm, MS2 tolerance: 0.06Da, only peptides scoring equal to or above the significance threshold as indicated in the score distribution were reported. Phospho-site assignment probability was estimated via Mascot and IMP-ptmRS (Proteome Discoverer v.2.4).

### PHF2 knockdown using siRNA

Transfection of siRNAs was performed using the NEON NxT Electroporation System. For each transfection, 2×10⁵ cells were used. Cells were trypsinised, counted, washed in PBS, and resuspended in 10 µL of Buffer R, and mixed with a final concentration of 20 nM of siRNA (non-targeting control pool and human PHF2 siRNA). Following electroporation, cells were plated in medium supplemented with ROCK inhibitor (10 µM) for 24 hours. The next day, once the cells had attached, they were induced for NMP differentiation as previously described. On day 3 of differentiation, RNA samples were collected for qPCR analysis. Relative gene expression values were normalised to scrambled siRNA controls prior to statistical analysis. Data from three independent biological replicates were analysed using unpaired two-tailed t-tests. Data are presented as mean ± standard deviation (SD). Statistical analyses were performed using Jamovi (version 2.7.17), and significance was defined as p < 0.05.

### PHF2 knock-out in hESCs

Two Integrated DNA Technologies (IDT) pre-designed guide RNAs targeting exon 1 of PHF2 were tested. Exon 1 was selected to maximise the likelihood of generating a frameshift mutation and functional knockout. The guide showing the highest editing efficiency was used for subsequent experiments (sequence: CAGTGACGTCGAGAACTACG). The guide RNA was assembled by annealing the crRNA and tracrRNA. crRNA and tracrRNA were resuspended to 200 μM in IDT duplex buffer. To prepare the gRNA, 10 μL of crRNA and 10 μL of tracrRNA were mixed and incubated at 95 °C for 5 minutes, then allowed to cool to room temperature to enable annealing. RNP complexes were prepared by mixing 1.5 µL 50 µM gRNA, 2.5 µL 61 µM Cas9, and 2.2 µL buffer (final reaction volume scaled for 2.2 reactions). For each transfection, 2×10⁵ cells were used. Cells were trypsinised, counted, washed in PBS, and resuspended in 10 µL Buffer R, and mixed with 2 µL RNP. Electroporation was performed using the Neon Transfection System with the following settings: 1150 V, 30 ms, 1 pulse. Cells were transferred into mTeSR medium supplemented with 30 ng/mL of bFGF, 10 ng/mL Noggin and 10 µM Y-27632 and plated on Geltrex-coated plates (10 µg/cm²). Seventy-two hours post-electroporation, a fraction of transfected cells was collected to assess PHF2 protein levels. Cells were lysed in protein lysis buffer, and total protein was quantified using the BCA assay. Protein samples were run in an SDS–PAGE and analysed by Western blot using an antibody against total PHF2. Band intensities were quantified using ImageJ and normalised to Total H3.

Comparison of the two guides indicated that the selected guide RNA (sequence as above) was most effective in reducing PHF2 protein levels and was therefore chosen for single-cell cloning. For clonal isolation, edited cells were plated at low density to obtain single-cell–derived colonies. Individual colonies were expanded and screened for PHF2 expression by Western blot as described above. Clones showing complete loss (or the strongest reduction) of PHF2 protein were selected for subsequent experiments.

### Genotypic validation of PHF2 knockout clones

To determine the nature of CRISPR-induced mutations, PCR products from knockout (KO) clones were subcloned to allow sequencing of individual alleles. Genomic DNA was extracted, and the targeted PHF2 region was amplified using PrimeSTAR GXL DNA Polymerase. Each 50 µl PCR reaction contained 10 µl 5X PrimeSTAR GXL Buffer, dNTPs, forward and reverse primers, PrimeSTAR GXL DNA Polymerase, 300 ng genomic DNA, and nuclease-free water to volume. Thermal cycling conditions: 98 °C for 2 minutes; 30 cycles of 98 °C for 10 seconds, 60 °C for 15 seconds, and 68 °C for 36 seconds; followed by a final extension at 68 °C for 2 minutes. PCR products were cloned using the StrataClone PCR Cloning Kit (Qiagen) according to the manufacturer’s instructions. PCR products were mixed with cloning buffer and vector mix, incubated at room temperature for 5 minutes and transformed into chemically competent cells. Transformed cells were plated onto LB-agar plates containing ampicillin and incubated overnight at 37 °C. Individual colonies were selected for plasmid extraction and Sanger sequencing to determine indel mutations at the PHF2 target locus.

### PHF2 knockout RNAseq and functional enrichment analyses

RNA-seq count data were analysed in R using the DESeq2 package. Differential gene expression between PHF2 knockout and wild-type samples was assessed using a negative binomial model with Wald tests and Benjamini–Hochberg correction. Genes with an adjusted p-value < 0.05 were considered significantly differentially expressed. Differentially expressed genes were classified as upregulated or downregulated based on the sign of the log2 fold change and analysed separately where indicated.

Functional enrichment analysis was performed using g:Profiler (version e113_eg59_p19_6be52918; https://biit.cs.ut.ee/gprofiler). Lists of significantly downregulated and upregulated genes were used as input, and enrichment was assessed against Gene Ontology (GO) Biological Process (BP), GO Molecular Function (MF), and KEGG pathway databases. The analysis was conducted using Homo sapiens as the reference organism with default settings. Multiple testing correction was applied using the g:Profiler built-in algorithm (g:SCS method), and adjusted p-values were calculated. Terms with adjusted p-values < 0.05 were considered statistically significant. To reduce redundancy and improve interpretability, broad parent GO terms were excluded, and representative biologically relevant terms were selected based on specificity and gene intersection size. Enrichment results were visualised using −log_10_(adjusted p-value).

### Statistical analyses

All experiments were performed with at least three independent biological replicates unless otherwise stated. Data are presented as mean ± standard deviation (SD) unless otherwise stated. Statistical analyses were performed using R, Perseus, GraphPad Prism, and Jamovi. Differential analyses were conducted using *limma* for proteomic data and DESeq2 for RNA-seq data. For siRNA experiments, statistical significance was assessed using unpaired two-tailed t-tests. Multiple testing correction was performed using the Benjamini–Hochberg method unless otherwise specified. For functional enrichment analysis, the g:SCS method implemented in g:Profiler was used. Unless otherwise stated, statistical significance was defined as an adjusted p-value (false discovery rate, FDR) < 0.05.

## Acknowledgements

We are grateful to colleagues Professors Kees Weijer and Val Wilson for thoughtful comments on this MS. This study was funded by a Wellcome PhD studentship to Elisenda Raga Gil WT 222318/Z/21/Z (part of 102132/B/13/Z) co-supervised by KS and GF. CA was funded by ERC-Stg-IDRE 715127. We are grateful to the MRC-PPU proteomics core facility (FL and Dr Houjiang Zhou at the beginning of this project) which is supported by MRC unit grant (MC_UU_00038). We are grateful to MRC-PPU Reagents and Services for generation of ERK2, RSK1 and PHF2 protein fragments and to Dr Tom McCartney for support in CRISPR guide design. We are also grateful to several University of Dundee, Faculty of Life Sciences facilities for their support: Human Pluripotent Stem Cell facility (Drs Lindsay Davidson and Margarita Kalamara) supported by NC3Rs grant (NC/NAM0010/1) to KGS and LD; Flow Cytometry and Cell Sorting facility (Drs Rosie Clarke and Arlene Rennie); and the Data Analysis Group (MG and Dr James Abbott).

The authors declare that they have no conflict of interest.

## Data and Resource Availability

**Mass spectrometry phosphoproteomic data** have been deposited in the ProteomeXchange Consortium via the PRIDE partner repository with the dataset identifier PXD069446.

**Project Name:** Phosphoproteomic screen of human neuromesodermal progenitors following brief exposure to MEK inhibitor PD032590

**Shiny app for exploring phosphoproteomic dataset** https://shiny.compbio.dundee.ac.uk/mgierlinski/public/phosphomek2/de/

**PHF2 ERK2 and RSK1 kinase assays mass spectrometry data** have been deposited in PRIDE with the dataset identifier PXD083663.

**Project Name**: Phosphoproteomics identifies ERK1/2/RSK substrates, including H3K9Me3 regulators, in human neuromesodermal progenitors

**RNA sequencing data for PHF2 knockout and WT hESCs** has been deposited with ArrayExpress accession number: **E-MTAB-17315** (note this is processed data; raw data is no longer available).

## Supplementary files list

**Supplementary data –** Excell spreadsheets

**Supplementary data 1** qPCR data for Figs 1 & 4

**Supplementary data 2** Functional classification of proteins exhibiting phosphorylation changes and motif analyses

**Supplementary data 3** Validated ERK or RSK substrates detected

**Supplementary data 4** RSK1& H3K9me3 WB band quantification data

**Supplementary data 5** Quantitative image-based cytometry (QIBC) source data

**Supplementary data 6** RNASeq data PHF2 KO hESC up and down regulated genes and GO term analysis

## Supplementary figures 1–9 – Raga Gil et al

**Figure S1.**
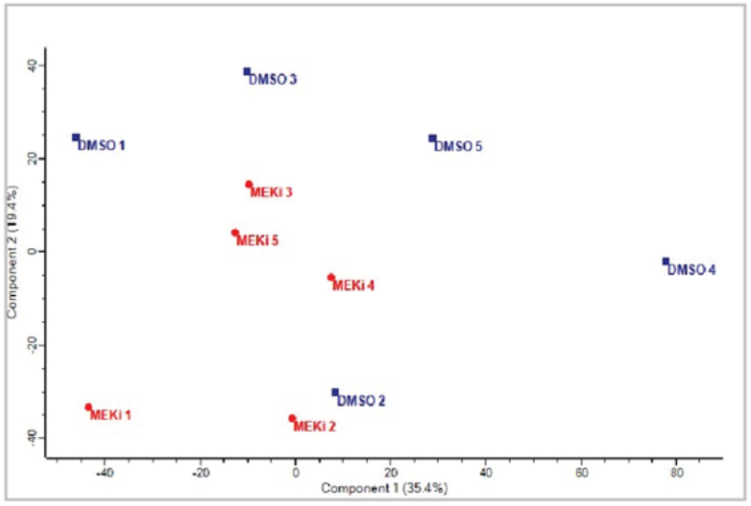
Principal Component Analysis (PCA) graphic showing lack of sample clustering across treatment conditions, n=5 biological replicate pairs (DMSO or MEKi/DMSO), created with MaxQuant.

**Figure S2.**
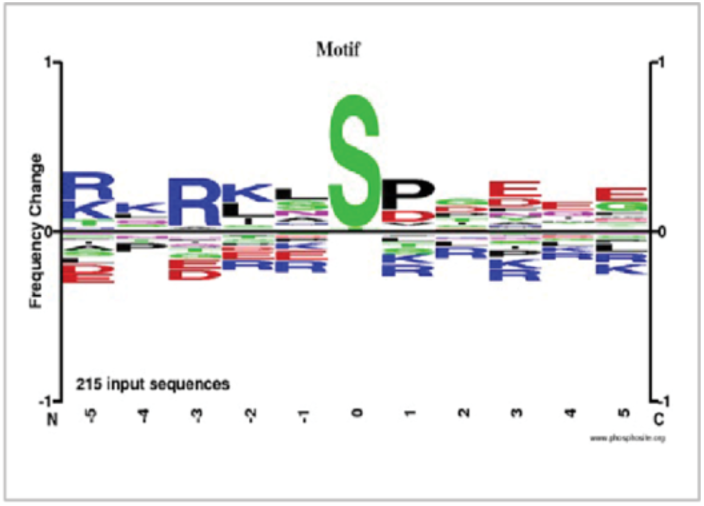
Phosphorylation logo Analysis confirming abundance of two main motifs R-X-X-S/T and S/T-P, created with WebLogo.

**Figure S3.**
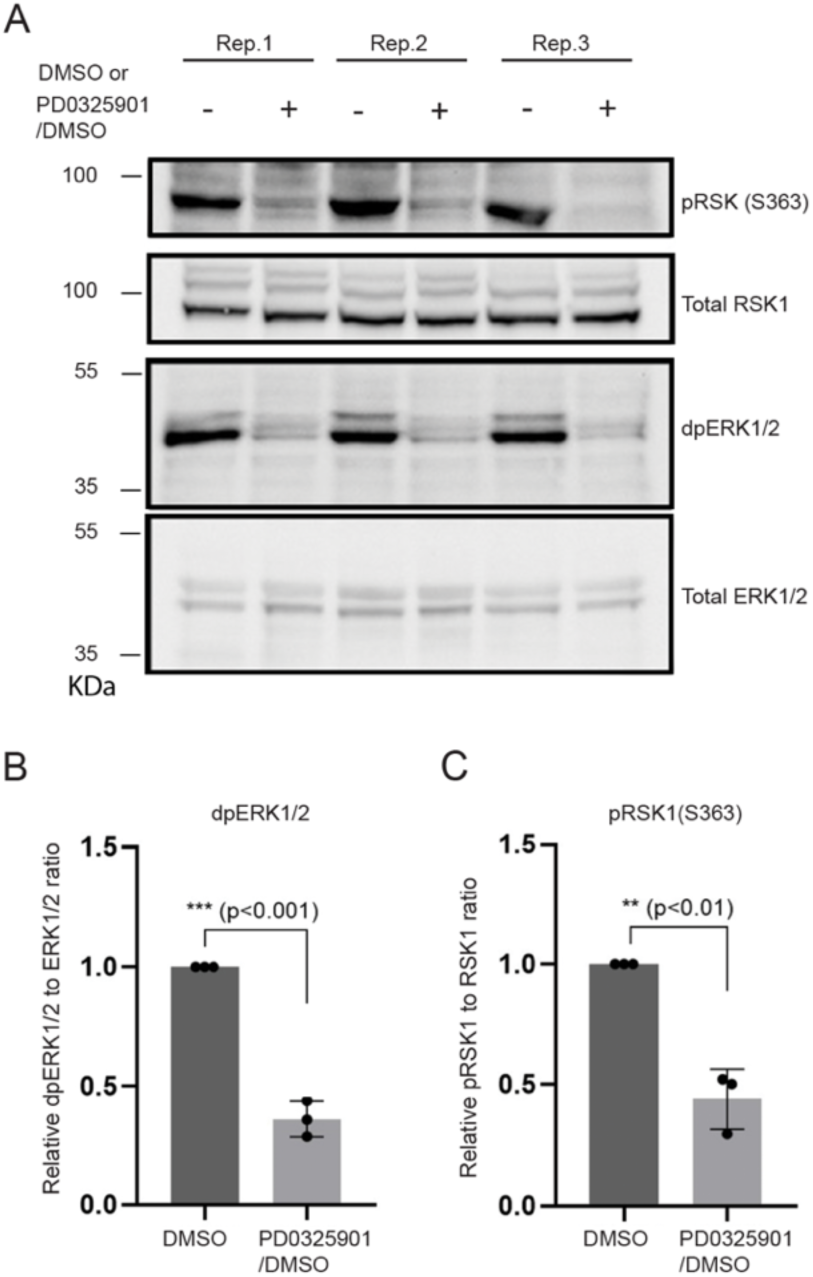
Western blot for pRSK1 dephosphorylation following MEK inhibition. (related to Figure 2D). hESC-derived NMPs were exposed to 3μM MEKi PD0325901/DMSO or DMSO for 3 hours. (A) Western blot confirming loss of dpERK1/2 and pRSK S363 on PD0325901 exposure in 3 biological replicates: band intensity quantifications (B) and (C). Data represent the mean ± SEM. Statistical analysis using unpaired two-tailed Student’s t-test, (quantification Supplementary data 4).

**Figure S4 (related Figure 3).**
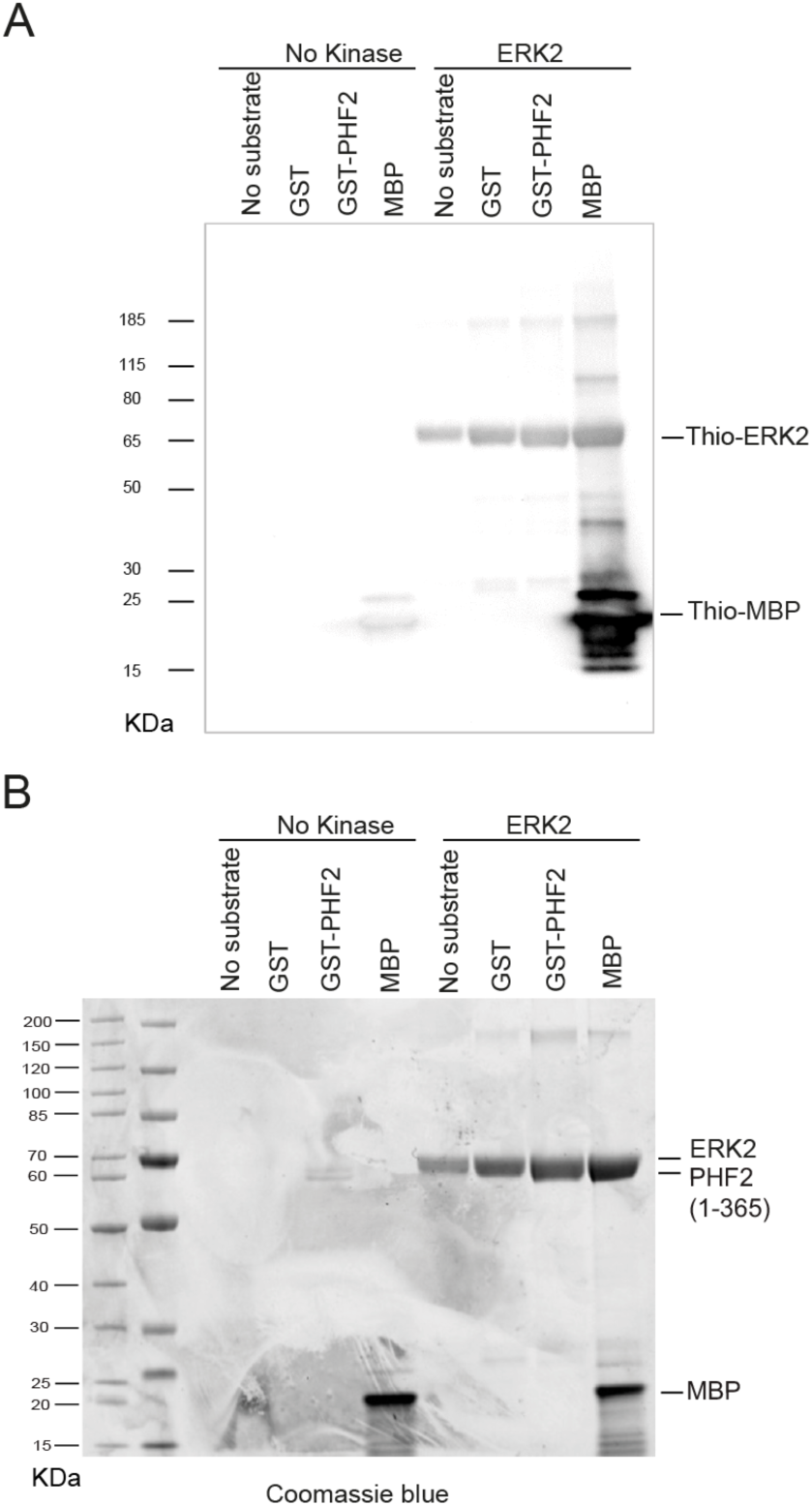
In vitro kinase assay for PHF2 N-terminal region with ERK2. (A) thiophosphorylation was not detected in PHF2 fragment 1 (1 to 365aa) in presence of ERK2, while the positive control MBP had a distinct band. In negative controls, substrates incubated with no kinase presented no band; (B) Coomassie blue staining, demonstrating a similar amount of protein across conditions, including the negative controls.

**Figure S5 (related Figure 3).**
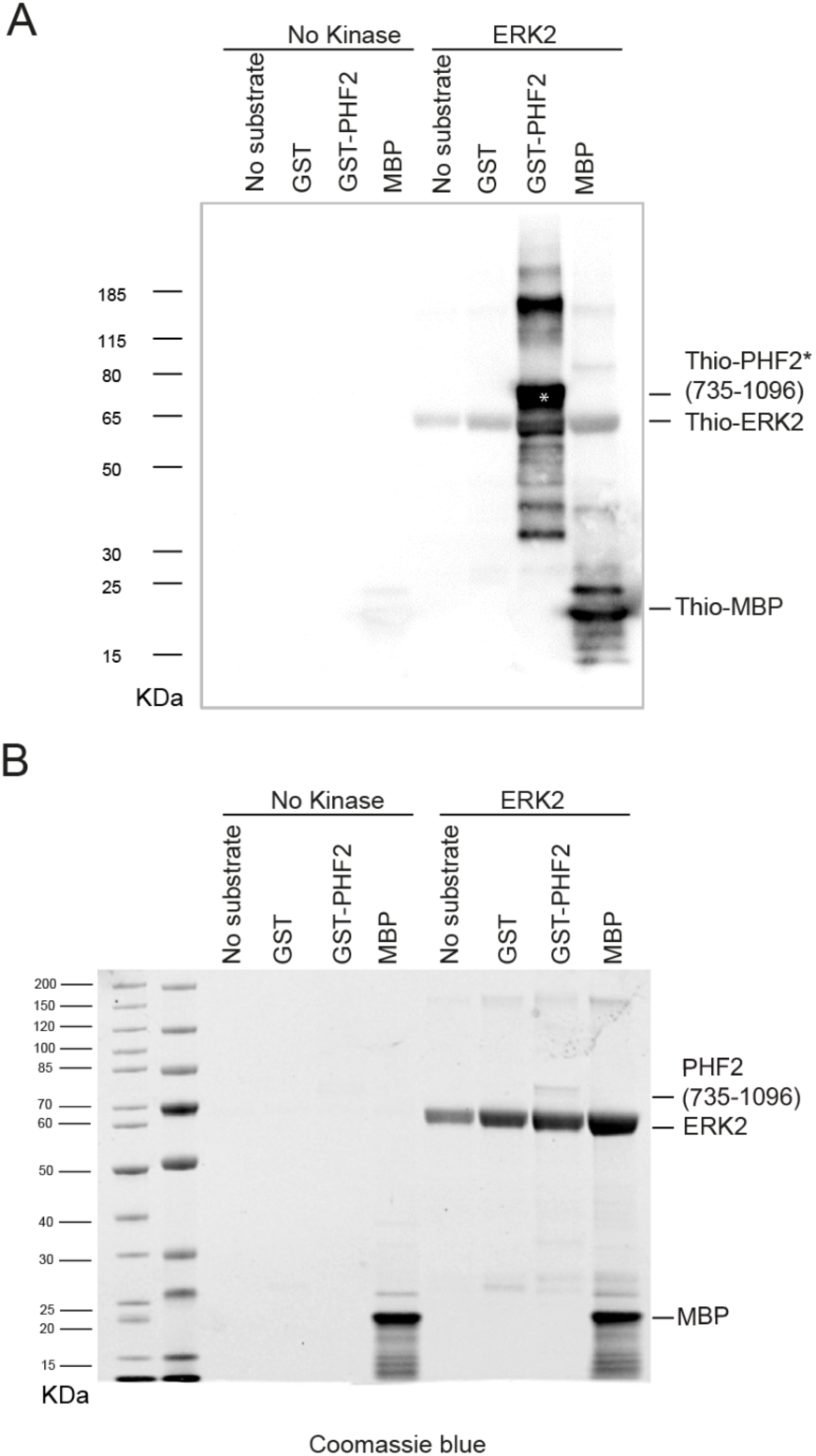
In vitro kinase assay for PHF2 C-terminal fragment with ERK2. (A) thiophosphorylation was detected in PHF2 fragment 3 (735 - 1096aa)(*) and positive control MBP in the presence of ERK2. In negative controls, substrates incubated with no kinase presented no band; (B) Coomassie blue staining, demonstrating a similar amount of protein in across conditions, including

**Figure S6 (related Figure 3).**
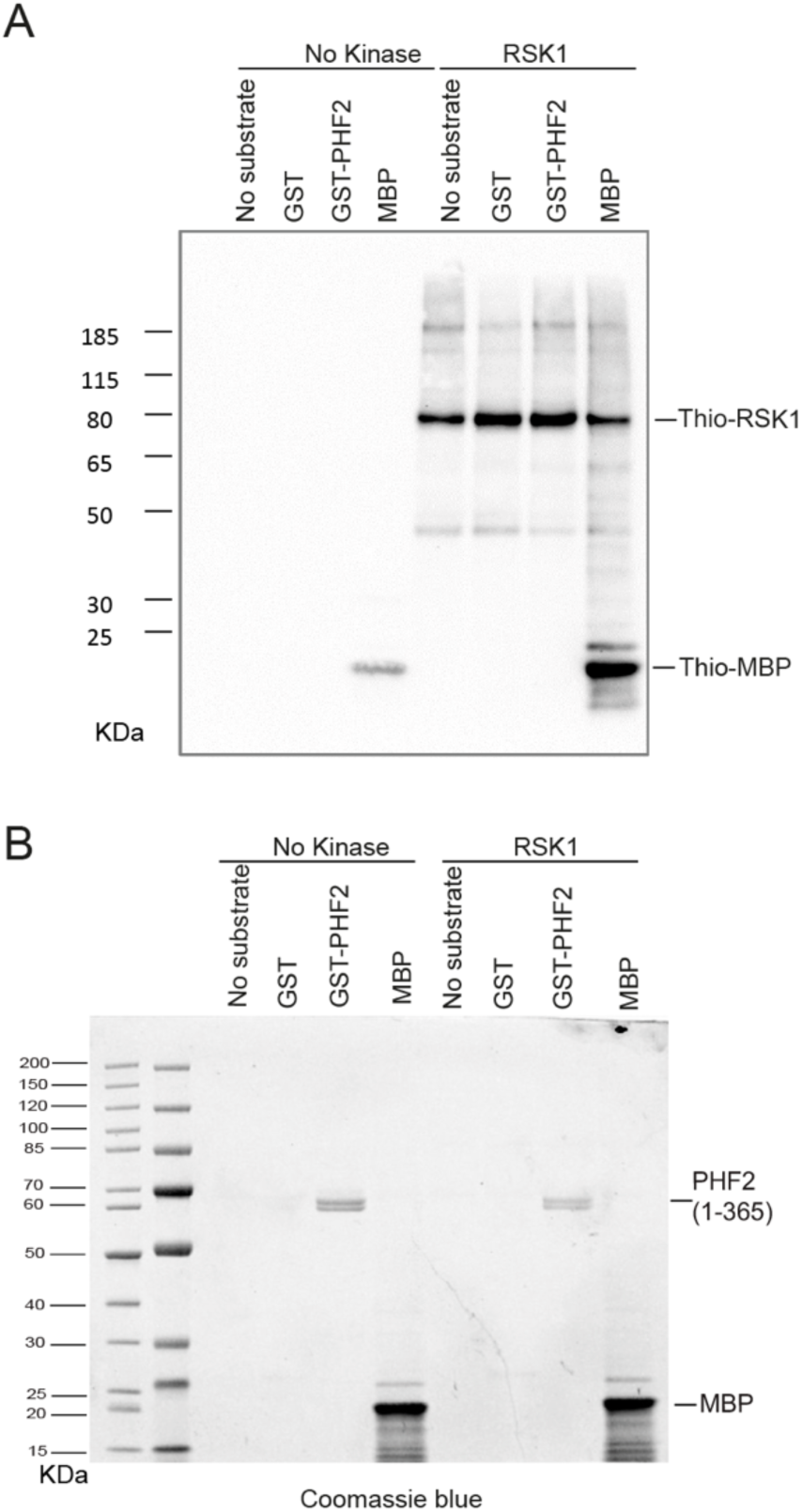
In vitro kinase assay with PHF2 (1-365) N-terminal with RSK1. (A) thiophosphorylation was not detected in PHF2 fragment 1 (1 to 365aa) in presence of RSK1, while positive control MBP and RSK1 auto-phosphorylation were detected. In negative controls, substrates incubated with no kinase presented no band; (B) Coomassie blue staining, demonstrating a similar amount of protein across conditions, including the negative controls.

**Figure S7 (related Figure 3).**
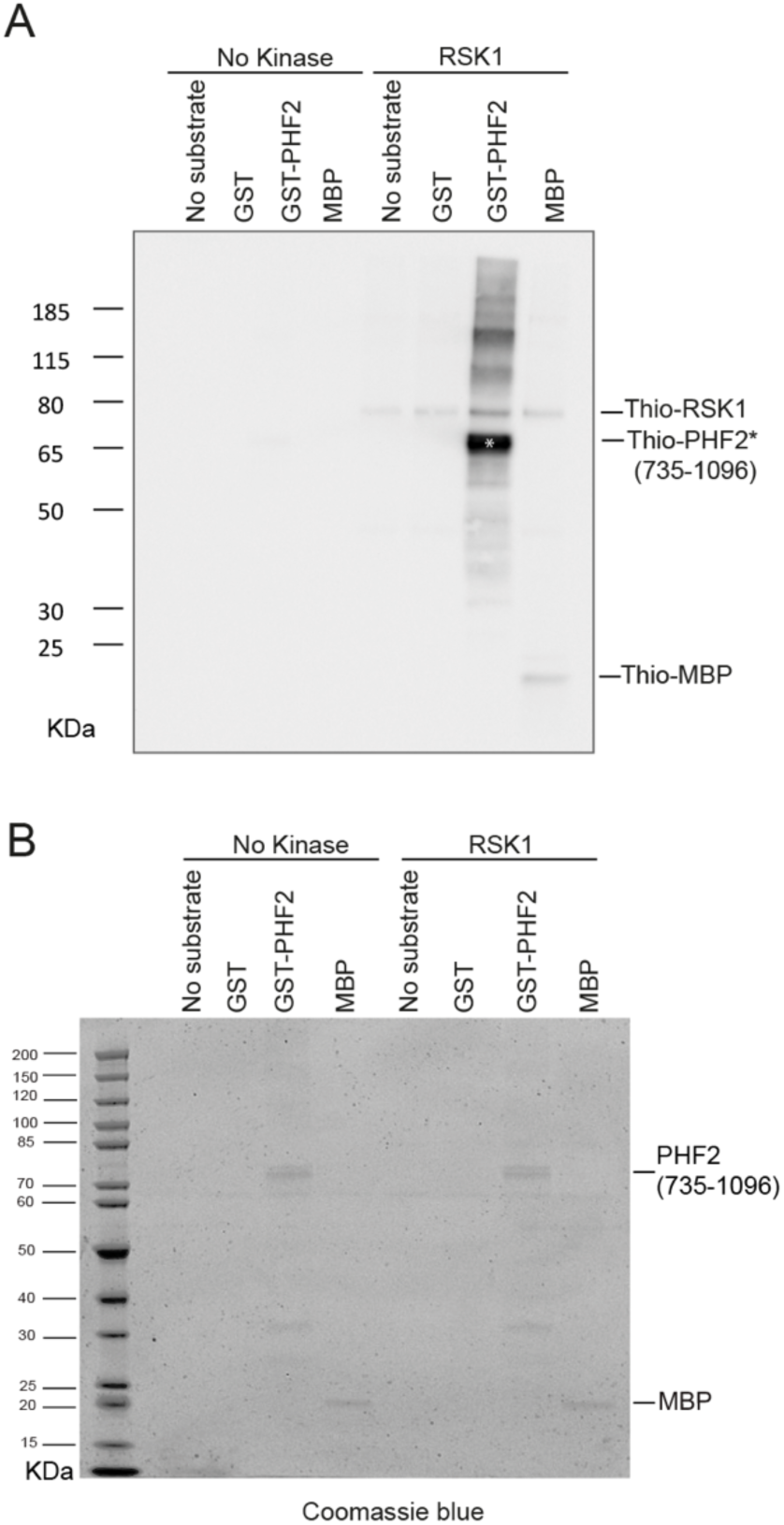
In vitro kinase assay with PHF2 (735-1096) C terminal with RSK1. (A) thiophosphorylation was detected in PHF2 fragment 3 (735 - 1096aa)(*) and positive control MBP in the presence of RSK1. In negative controls, substrates incubated with no kinase presented no band; (B) Coomassie blue staining, demonstrating a similar amount of protein in across conditions, including

**Figure S8 (related to Figure 4D).**
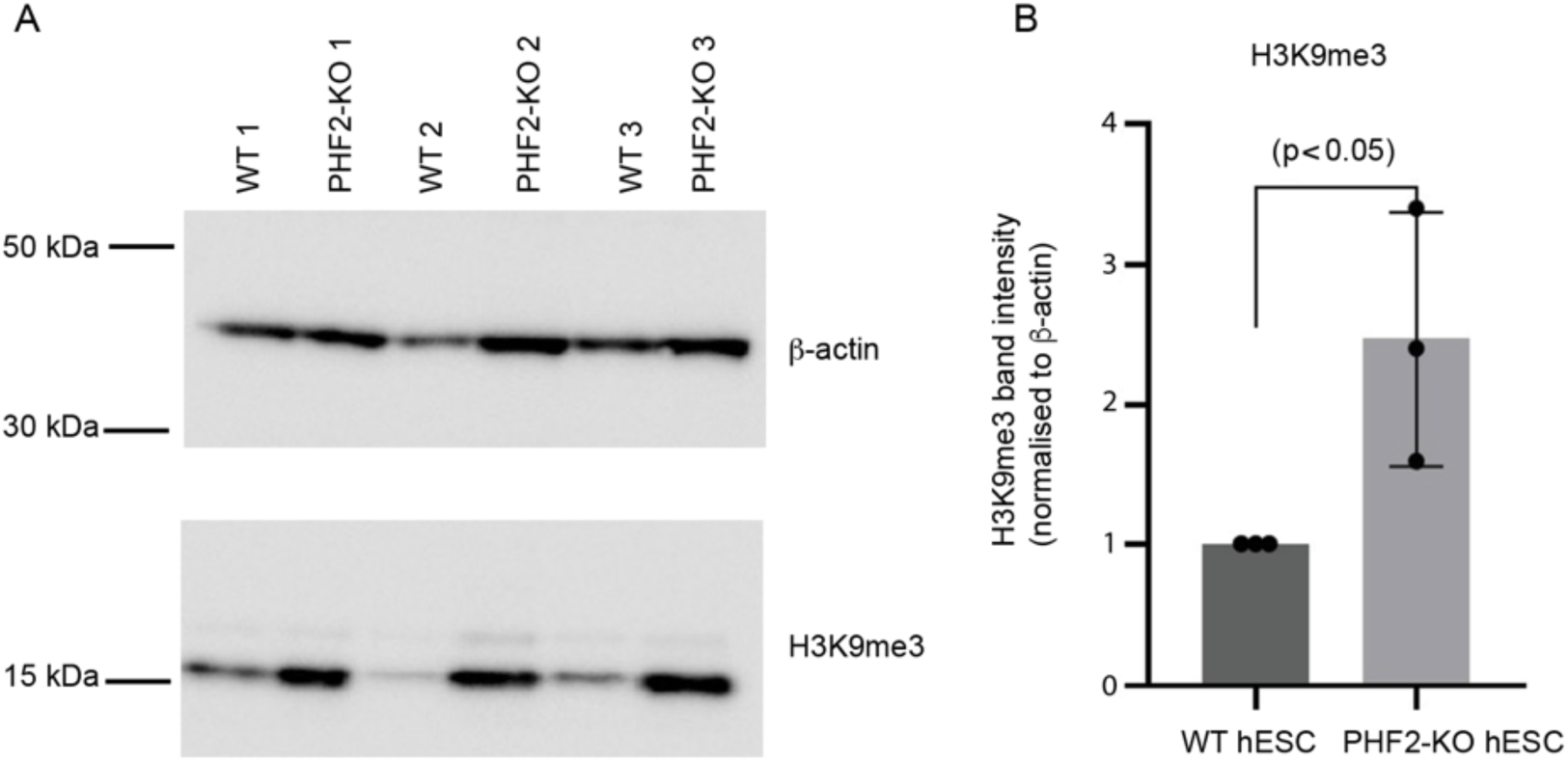
H3K9me3 levels are increased in PHF2 KO compared with WT hESCs. (A) Western blot for three independent experiments; (B) Bar graph showing H3K9me3 band intensity normalized to β-actin in hESC WT and hESC PHF2 KO cells. Data represent the mean ± SEM. Statistical analysis using unpaired two-tailed Student’s t-test, (quantification Supplementary data 4).

**Figure S9 (related to Figure 4E).**
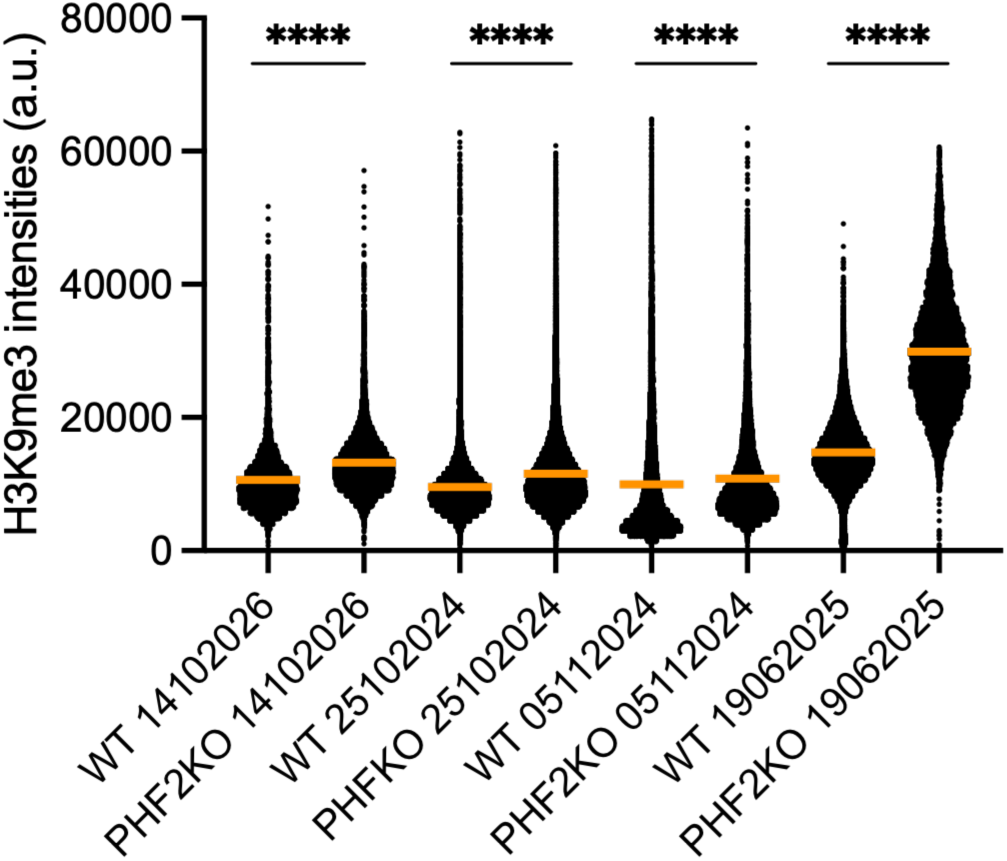
Quantitative image-based cytometry (QIBC) analysis showing mean intensity of H3K9me3 in WT and PHF2 KO hESCs of 4 biological replicates pairs (one sample t-test in Graph prism) (source data Supplementary data 5)

## Supplementary tables 1-4 – Raga Gil et al (separate References below)

**Table S1.**
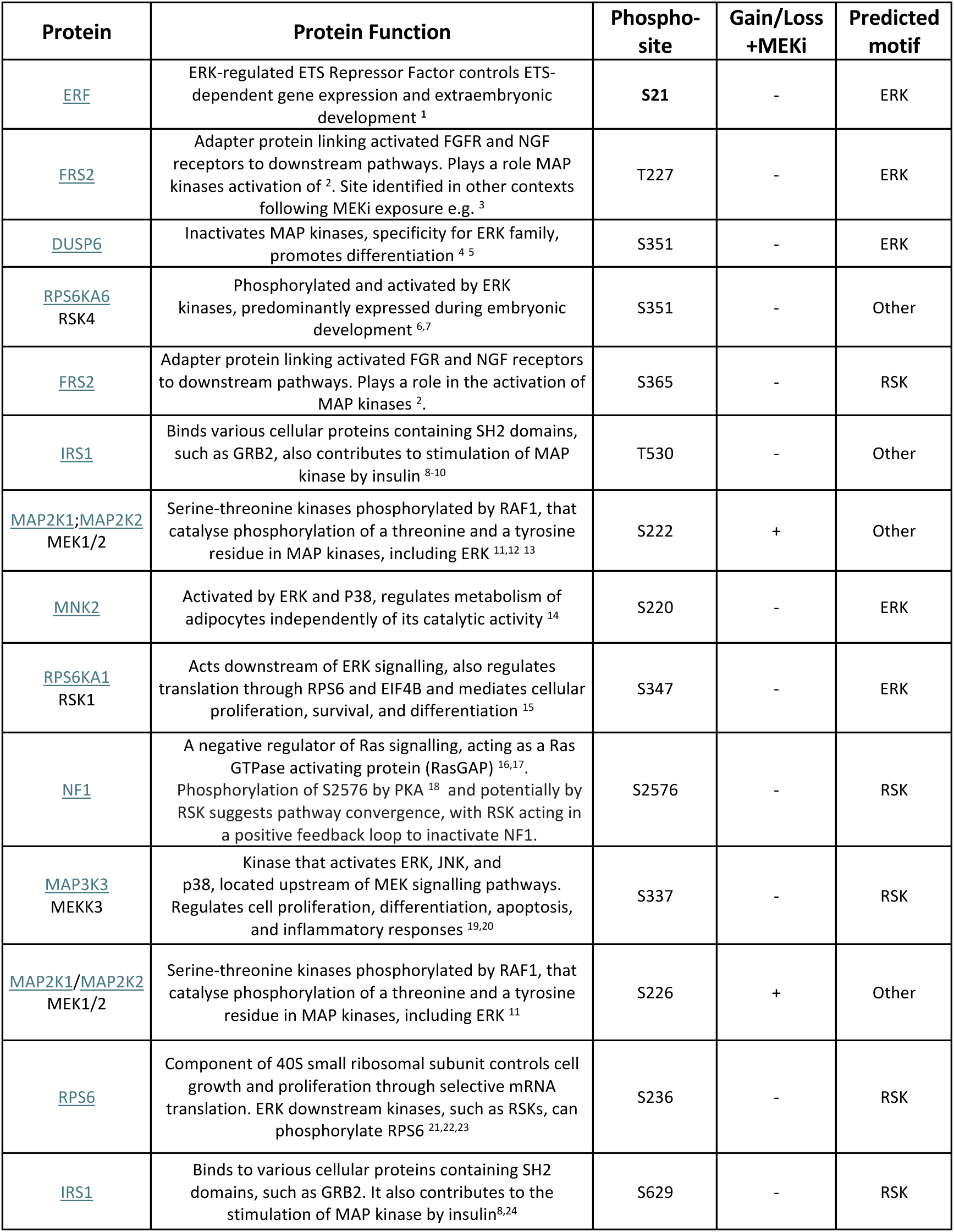
MAPK pathway protein phosphorylation changes following acute MEKI exposure in hNMPs arranged from lowest to highest FDR (FDR < 0.05). Hyperlinks to protein on Phosphosite.org (PhosphoSitePlus v6.8.2). References in bold are to studies that validate ERK or RSK phosphorylation of reported site in other contexts.

**Table S2.**
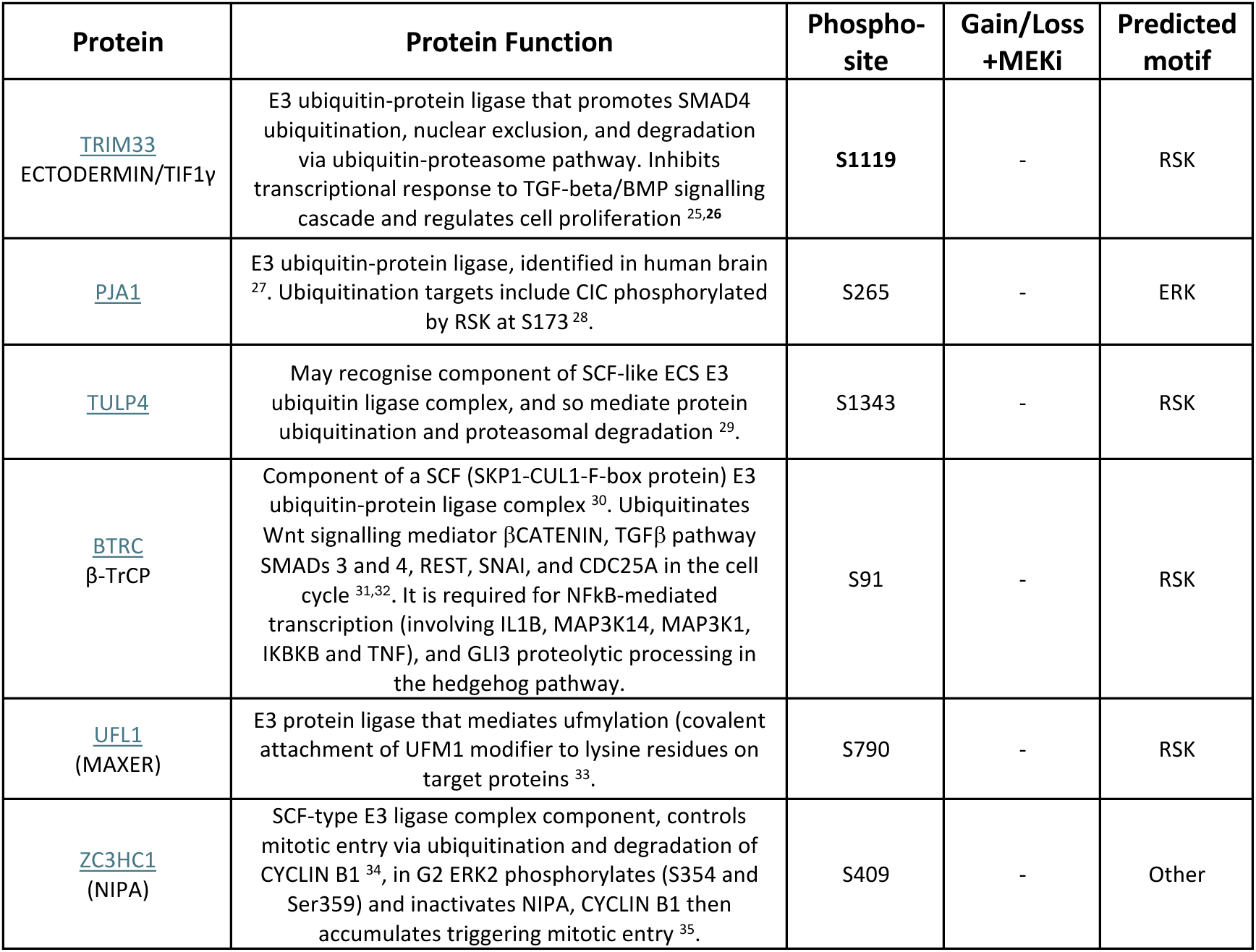
Proteins with E3 ligase function. arranged from lowest to highest FDR (FDR < 0.05). Hyperlinks to protein on Phosphosite.org (PhosphoSitePlus v6.8.2). Reference(s) in bold are to studies that validate ERK or RSK phosphorylation of reported site in other contexts.

**Table S3.**
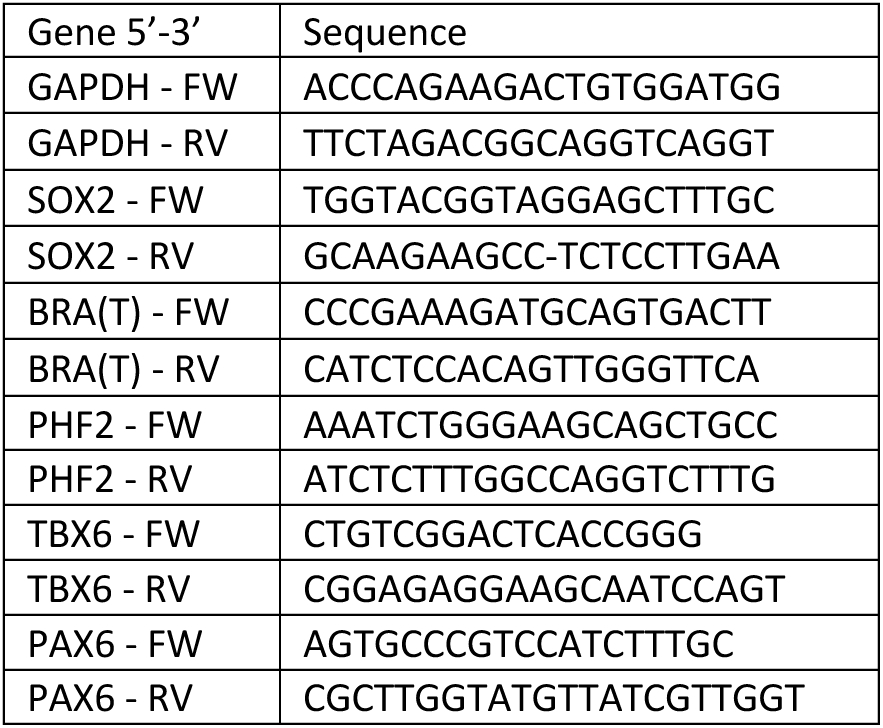
qPCR primer sequences.

**Table S4.** Primary antibodies use and dilutions. * Note The antibody used to detect RSK1 phospho-site S363 recognises this S in the sequence TPKD**S**PGIPP, however S is at position 347 in the protein Q15418-4 (the isoform was used by MaxQuant and listed in the Shiny App data integration tool provided in this study). The antibody detects the same phospho-site in the same sequence in isoform Q15418-1 but this is centred at 363a, i.e. the same phosphosite, but with different positions in different isoforms. UniProt: 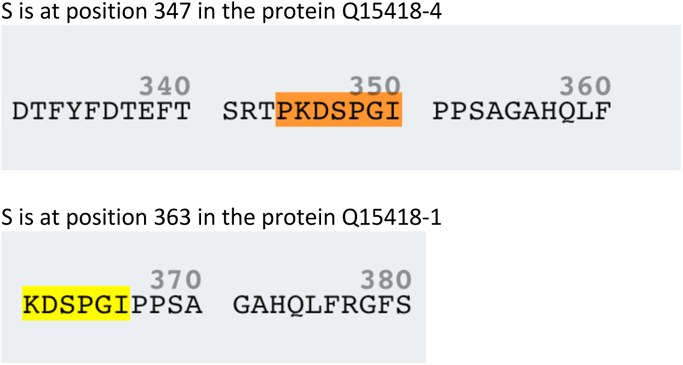

| **Antibody** | **Application** | **Dilution / Concentration** |
|---|---|---|
| Beta actin | Western blot | 1:1000 |
| Brachyury (BRA / T) | Immunofluorescence | 1 µg/ml |
| Brachyury (BRA / T) | Flow cytometry | 1:1000 |
| GAPDH | Western blot | 1:1000 |
| H3K9me3 | Immunofluorescence | 1:500 |
| H3K9me3 | Western blot | 1:4000 |
| phospho-p44/42 ERK1/2 | Western blot | 1:5000 |
| RPS6KA1-S363 (RSK1) * | Western blot | 1:1000 |
| Total p44/42 Erk1/2 | Western blot | 1:5000 |
| Total RPS6KA1 (RSK1) | Western blot | 1:1000 |
| Total PHF2 | Western blot | 1:1000 |
| SOX2 | Immunofluorescence | 5 µg/ml |
| SOX2 | Flow cytometry | 1:1000 |

## Notes

### Competing Interest Statement

The authors have declared no competing interest.

### Summary of Updates

This is a formatting revision and update to include Supplementary data files. The header has been removed to avoid overlap of the manuscript text with the BioRxiv header and the top page margin has been increased. Table 3 text has minor edits to reduce size and allow table legend to be on the same page. Figure size was slightly adjusted for the same reason. We also used this opportunity to include two missing ORCIDs, for Elisenda Raga Gil and Lindsay Davidson and to correct author order in the submission system.

